# A barrier to biventricular repair: An *NRG1*⁺ fibroblast and non-canonical collagen program in endocardial fibroelastosis

**DOI:** 10.64898/2026.12.01.770682

**Authors:** Daniel Diaz-Gil, Sarah U. Morton, Pratiksha Pradhan, Julia Gaal, Gregor Gierlinger, Renata Caroline Costa De Freitas, Kerstin Saraci, Verena Gebert, Alexa Von Mueffling, John E. Mayer, Taku Kasai, Sasha A. Singh, Elena Aikawa, Shannan J. Ho Sui, Sitaram M. Emani, Elizabeth D. Blume, Pedro J. del Nido, Christine E. Seidman, Jonathan G. Seidman, Ingeborg Friehs

**Author notes:** Corresponding authors: Daniel Diaz-Gil, MD, Department of Cardiology, Boston Children’s Hospital, 300 Longwood Ave, Boston, MA 02115;., Ingeborg Friehs, MD, Department of Cardiac Surgery, Boston Children’s Hospital, 300 Longwood Ave, Boston, MA 02115;.

## Abstract

**Background:** Endocardial fibroelastosis (EFE) is a rare heart condition in children with hypoplastic left heart syndrome and other left-sided obstructive lesions, characterized by fibroelastic thickening and stiffening of the ventricular endocardium. Associated diastolic dysfunction is a major barrier to durable biventricular repair, yet its cellular and molecular basis remains poorly understood.

**Methods:** Using single-nucleus RNA sequencing, we profiled 37 028 nuclei from the left ventricle of 8 children with EFE and 6 non-failing controls, resolving 33 cell states. We compared disease states against a fetal-to-adult atlas of healthy hearts and two adult comparators (aortic stenosis [AS] and heart failure with preserved ejection fraction [HFpEF]).

**Results:** EFE was a coordinated, multi-compartment remodeling process rather than a localized endocardial fibrosis. EFE comprised an *NRG1*⁺ activated fibroblast, a myofibroblast-like smooth-muscle state, and a transitional endocardial-endothelial state, all enriched in EFE. Oxidative cardiomyocytes were depleted. The mesenchymal states converged on a non-canonical collagen program (*COL14A1*, *COL21A1*, *ABI3BP*) that remained significant after adjustment for age and sex. Cardiomyocytes showed a de-differentiation signature (loss of *HOPX*; gain of *DCLK1*, *NTRK3*, and *MAP2*), also robust to this adjustment. In healthy hearts, *NRG1*⁺ fibroblasts fell from roughly a quarter of fetal fibroblasts to near-absent levels in adults, and *NRG1* was silent in adult AS despite ventricular loading. In adult HFpEF, the *NRG1*⁺ fibroblast signature was higher, and fibroblasts re-expressed the fetal genes *NRG1* and *ERBB4*. Reverse-signature screening predicted that inhibitors of histone deacetylases (HDAC), the tyrosine kinase SRC, and mitogen-activated protein kinase kinase (MEK) reverse the mesenchymal program while sparing cardiomyocytes.

**Conclusions:** These findings identify an *NRG1*⁺ fibroblast population and a non-canonical collagen program in EFE that contribute to diastolic dysfunction and limit biventricular repair. Their presence in adult HFpEF further implicates these mechanisms in impaired ventricular filling and highlights the potential of antifibrotic, NRG1-sparing therapeutic strategies.

**Clinical Perspective:** *What Is New?:*

- In the left ventricle of children with endocardial fibroelastosis and hypoplastic left heart syndrome or other left-sided obstructive lesions, an *NRG1*⁺ activated fibroblast, a matrix-producing smooth-muscle state, and an endocardial state in mesenchymal transition expand. The fibroblast and smooth-muscle states share a non-canonical collagen program (*COL14A1*, *COL21A1*, *ABI3BP*).
- Part of this fibroblast program, including *NRG1*, is restricted to the fetal stage in healthy hearts, is absent from adult aortic stenosis despite pressure load, and is engaged in adult heart failure with preserved ejection fraction.

*What Are the Clinical Implications?:*

- In children with borderline left ventricles undergoing biventricular repair, resection removes the fibroelastic layer, but the fibroblast program also involves the adjacent myocardium and could be targeted by a treatment that complements the repeated resections these children now depend on.
- *NRG1* marks this fibroblast state and is a candidate circulating readout of it, to be tested against tissue and measures of diastolic function in the same patients.
- Drug classes predicted to reverse the program while sparing cardiomyocytes, including HDAC, SRC, and MEK inhibitors, are candidates for preclinical testing.

## Introduction

Diastolic dysfunction is a central and poorly treated problem across congenital heart disease, from borderline left hearts undergoing rehabilitation to full systemic ventricle failure. The resulting heart failure is among the leading causes of death and need for transplantation in both single-ventricle and biventricular-repair patients.^1,2^ Diastolic function is governed by both the active, energy-dependent reuptake of calcium during relaxation and the passive stiffness of the myocardium and its extracellular matrix.^3^ Fibrosis and matrix remodeling are known contributors to this stiffness in congenital heart disease.^4^ In children with a borderline left ventricle, invasive pressure-volume analysis attributes diastolic dysfunction to increased passive chamber stiffness, with no difference detected in active relaxation.^5,6^ However, in children we still do not know the cell types and transcriptional programs that produce the matrix and the cardiomyocyte changes that accompany it. Endocardial fibroelastosis (EFE), one of the most severe causes of diastolic dysfunction and one of the most overt forms of fibroelastic thickening in congenital heart disease, provides an opportunity to define these programs.

EFE is a fibroelastic thickening of the ventricular endocardium caused by a buildup of collagen and elastin beneath it.^7^ It arises predominantly on the left side of the heart, in obstructive lesions across the hypoplastic left heart syndrome (HLHS)-to-critical-aortic-stenosis spectrum, where abnormal blood flow and increased mechanical loading stress on the developing left ventricle may trigger its formation.^8–10^ In children undergoing left ventricular (LV) recruitment surgery,^11^ surgeons may use a staged approach to remove EFE, repair the valves, and enlarge the outflow tract. Unfortunately, EFE frequently recurs, and recurrence is associated with worse heart function and outcomes.^12–16^ No medications can yet prevent or reverse EFE, partly because we still do not fully understand the cell types and molecular mechanisms that cause it.^17^

EFE is thought to develop through endothelial-to-mesenchymal transition (EndMT). In this process, endocardial endothelial cells acquire a fibrogenic phenotype and deposit subendocardial matrix.^7,18^ Studies suggest that mechanical strain triggers this transition in the immature endocardium through TGF-β activation,^10^ and experimental treatments such as BMP7 supplementation, losartan, or statin-mediated induction of KLF2 reduce EFE formation.^7,19,20^ However, it is unclear whether EndMT explains the full cellular composition of the human EFE lesion, or whether the mural, fibroblast, and cardiomyocyte compartments also undergo important changes. A recent single-nucleus and spatial multi-omics study of EFE associated with HLHS found an excess of endothelial cells with reduced endothelial identity and pro-fibrotic, EndMT-associated reprogramming, suggesting that endothelial dysfunction is a key part of the disease.^21^ Other single-nucleus studies in congenital heart disease have also identified disease-associated cardiomyocyte and activated fibroblast states across lesions.^22^ Building on this foundation, it is unclear which cells produce the fibroelastic matrix, which mural and fibroblast programs deposit collagen and elastin within the lesion, how that matrix program relates to EndMT, and whether it is unique to EFE or part of a shared response to ventricular stress. Answering these questions and identifying the signaling pathways and potential therapies are important for moving EFE from a surgically treated disease to one that can also be treated with medications, with the goal of improving outcomes after biventricular repair.

In this study, we examined the cells involved in human EFE by analyzing single-nucleus RNA sequencing data from LV myocardium collected during surgery from children with EFE across the HLHS-to-critical-aortic-stenosis spectrum and from pediatric non-failing controls. We identified the main cell types in the disease tissue, measured disease-associated changes by patient, studied how the cells may signal each other, tested our main findings in an independent HLHS cohort using proteomics, and compared them with adult hearts exposed to pressure overload (aortic stenosis) and with adult heart failure with preserved ejection fraction (HFpEF). Together, these analyses allowed us to test whether these changes reflect a general response of the ventricle to pressure load, and to identify possible treatment targets for diastolic dysfunction that can limit biventricular repair.

## Methods

### Data availability

Single-nucleus RNA sequencing data (raw reads, count matrices, and the annotated atlas) are deposited in the Gene Expression Omnibus (accession GSE355415). The mass spectrometry proteomics data are deposited in the ProteomeXchange Consortium via the PRIDE partner repository (dataset identifier PXD087763; https://doi.org/10.6019/PXD087763). The analysis code is archived on Zenodo (https://doi.org/10.5281/zenodo.24403248) and GitHub (https://github.com/DanielDiaz-Gil/EFE_snRNA_atlas), both made public at publication. D. Diaz-Gil had full access to all the data in the study and takes responsibility for its integrity and the data analysis.

### Human samples

We obtained ventricular myocardial tissue from 8 children with EFE spanning the hypoplastic left heart to critical aortic stenosis spectrum and from 6 pediatric non-failing control donors. It was collected with written informed parental consent and patient assent (where applicable) under Boston Children’s Hospital Institutional Review Board protocol P00026224 (approved 8 August 2017). Tissue for RNA *in situ* hybridization came from six patients with EFE under the same protocol and consent; one of them was also a donor of the single-nucleus data. Tissue for proteomics was obtained under the same protocol. Non-failing control tissue was obtained under Boston Children’s Hospital Institutional Review Board protocol 10-08-0404 (approved 11 November 2010). Diastolic dysfunction was defined as a left-ventricular end-diastolic pressure (LVEDP) of 13 mmHg or higher at the last catheterization that entered the left ventricle before the resection that supplied the tissue (5 patients) or, when no such study existed, at the preoperative case conference (1 patient).

### Single-nucleus RNA sequencing

We isolated nuclei from frozen left ventricular myocardium and processed them for single-nucleus RNA sequencing as previously reported.^23^

### Differential abundance analysis

Per-donor cell-state proportions were centered log-ratio (CLR)-transformed and compared between EFE and control donors using a two-sided Wilcoxon rank-sum test, with Benjamini–Hochberg (BH) correction applied across states.

### Differential gene expression

We aggregated counts into patient-level pseudobulk profiles for each cell state and assessed differential expression (log2 fold change, logFC) between EFE and control using edgeR v4.10.1 (limma v3.68.4).^24,25^ The primary model tested the effect of condition (design ∼condition; Model A); a second model also adjusted for age and sex (∼condition + age + sex; Model B).

### Signaling, *in situ* hybridization, and proteomics

We inferred cell-cell communication per condition with CellChat, tested ligand-receptor pairs at the donor level, and ranked candidate upstream ligands of the vFB1.2 program with NicheNet. We localized transcripts by RNAscope *in situ* hybridization and measured the proteome of an independent cohort by mass spectrometry (Supplemental Methods 3, 8 to 10, and 14).

### Statistics and reproducibility

Tests were two-sided unless stated otherwise and corrected for multiple comparisons using the Benjamini–Hochberg method (false discovery rate, FDR). The patient was the unit of analysis for differential abundance and pseudobulk differential expression. Details of all methods are in the Supplemental Methods, and additional results and their discussion in the Supplemental Results.

## Results

### Study cohort and single-nucleus atlas

We profiled LV myocardium obtained at recruitment surgery from 8 children with EFE and from 6 pediatric non-failing control donors using single-nucleus RNA sequencing (EFE: median age 1.2 years; controls: median age 0.2 years; Table S1). After quality-control filtering, we retained and integrated 37 028 donor nuclei. Unsupervised clustering resolved the major cardiac lineages into 33 cell states (Figures 1A and 1C; Table S2).

**Figure 1.**
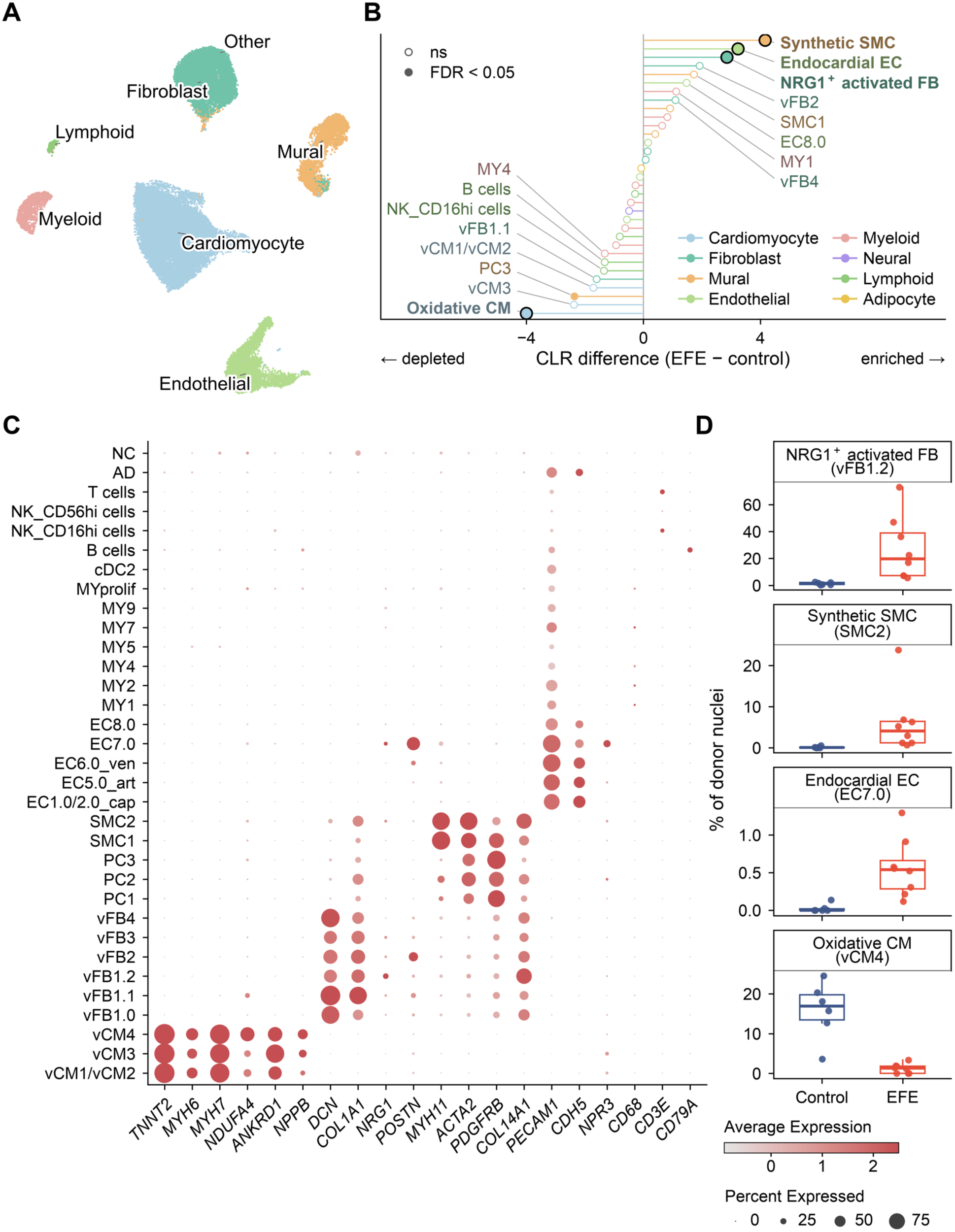
Single-nucleus atlas and compositional remodeling of EFE. (**A**) UMAP of all 37 028 nuclei, colored by the six cardiac lineages; the 33 cell states resolved within each lineage are shown in the supplementary per-lineage UMAPs. (**B**) Differential cell-state abundance (per-donor CLR), with states ordered by effect size and colored by lineage; the synthetic/activated smooth-muscle state SMC2, the transitional endocardial-endothelial state EC7.0 and the *NRG1*⁺ activated fibroblast vFB1.2 are enriched and the oxidative cardiomyocyte state vCM4 is depleted, each with complete donor-level separation (*P* = 0.0024, FDR = 0.020). (**C**) Dot-plot of state-defining markers across all 33 states, including *NRG1* (vFB1.2), *MYH11*/*ACTA2* (SMC2), *NPR3* (EC7.0), *NDUFA4* (vCM4), and *ANKRD1*/*NPPB* (vCM3). (**D**) Per-donor abundance of the four disease-defining states (percentage of donor nuclei, control versus EFE); vFB1.2, SMC2, and EC7.0 are near-exclusively EFE-derived (95.6%, 98.1%, and 96.5% of nuclei), and vCM4 is depleted.

In EFE, the *NRG1*⁺ activated fibroblast (vFB1.2), the synthetic/activated smooth-muscle state (SMC2), and the transitional endocardial-endothelial state (EC7.0) increased, while the oxidative cardiomyocyte state (vCM4) was depleted (Figure 1B; Table S3). For each of these states, the abundance differences were significant (*P* = 0.0024, FDR = 0.020 for each). vFB1.2 was disease-restricted (95.6% of its nuclei came from EFE hearts) and was present in all 8 patients (Figure 1D; Supplemental Results 1). No myeloid or lymphoid state differed significantly in abundance (Table S3; Supplemental Results 5). In the deposited multiome data of a recent study of HLHS-associated EFE,^21^ reprocessed with our cell-state definitions, all three expanded states were present in every EFE heart, and SMC2 was more abundant in each EFE heart than in any control (Supplemental Methods 17; Supplemental Results 11).

### A mural and fibroblast collagen-matrix program is central to EFE

The activated fibroblast vFB1.2 was defined by *NRG1*, which was expressed in 22.7% of vFB1.2 nuclei compared with 1.3% of nuclei in other states (logFC 4.35, FDR = 0.0028; Figures 1C and 4A). vFB1.2 and the expanded smooth-muscle state SMC2 shared 33 genes that were upregulated in EFE in both states, including *COL14A1*, *HMCN1,* and *KCNMA1* (Figure 2C; Tables S4 through S6). vFB1.2 also co-expressed two mechanosensors, the stretch-activated cation channel *PIEZO2* and the mechanosensitive potassium channel *KCNMA1*.

**Figure 2.**
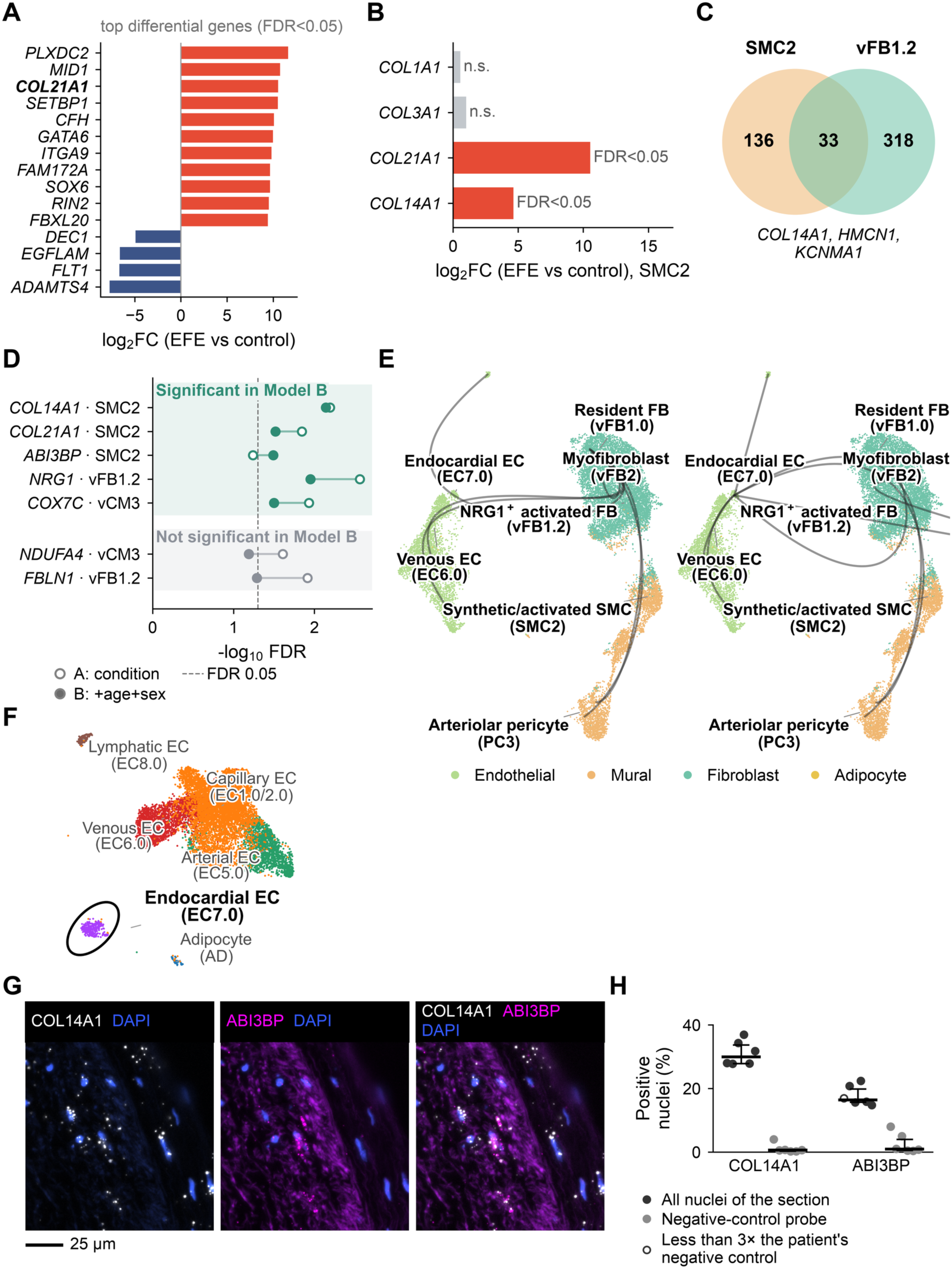
A mural and fibroblast collagen-matrix program is central to EFE. (**A**) Top differentially expressed genes in the synthetic/activated smooth-muscle state SMC2 (EFE versus control; FDR < 0.05), including the upregulated collagens *COL14A1* and *COL21A1*. (**B**) SMC2 collagen contrast: *COL14A1* (logFC 4.6) and *COL21A1* (logFC 10.5) are upregulated, whereas the fibrillar collagens *COL1A1* and *COL3A1* are unchanged. SMC2 was sparse in controls (18 nuclei, 2 of 6 donors), so magnitudes are directional. (**C**) Genes upregulated in both SMC2 and vFB1.2 (logFC > 0, FDR < 0.05): 33 are shared, including *COL14A1*, *HMCN1*, and *KCNMA1*. (**D**) Disease genes before and after adjustment for age and sex (−log₁₀ FDR; A = condition, B = +age+sex), each in the cell state shown: the matrix genes *COL14A1*, *COL21A1*, and *ABI3BP*, *NRG1*, and *COX7C* are significant after adjustment (*ABI3BP* in SMC2 only after it); *NDUFA4* and *FBLN1* are not. (**E**) Slingshot pseudotime of the mural and fibroblast nuclei: the unconstrained (EFE) trajectory (left) roots in the resident fibroblast (vFB1.0) and links the same pericyte (PC3), SMC2, and vFB1.2 states, whereas imposing EC7.0 as the root recovers an endothelial-to-mesenchymal ordering (right). Rooting does not establish directionality. (**F**) The transitional endocardial-endothelial state EC7.0, highlighted on the endothelial UMAP, is endocardial (*NPR3*⁺) and co-expresses EndMT-associated genes (quantified per state in Figure S4). (**G**) RNA *in situ* hybridization of the EFE layer of one patient (patient 5 of Table S8): *COL14A1* (white) and *ABI3BP* (magenta), alone and together, with DAPI (blue). Each picture is 125 µm wide; scale bar, 25 µm. (**H**) Share of all nuclei with at least one dot of *COL14A1* (median 30%, range 28 to 37) and of *ABI3BP* (median 16%, range 15 to 22), beside the negative-control probe on the control section of the same patient. One circle per patient (n = 6). Open circle: less than 3 times the patient’s negative control. Bars: median and quartiles.

SMC2 upregulated the non-canonical collagens *COL14A1* and *COL21A1* (logFCs 4.6 and 10.5), whereas the fibrillar collagens *COL1A1* and *COL3A1* were unchanged (Figures 2A and 2B).

We then retested each gene after adjustment for age and sex (Model B; Figure 2D). The matrix program remained significant: *COL14A1* in six fibroblast and mural states, *COL21A1* in PC1 and SMC2, and *ABI3BP* in vFB1.2 and vFB2. *NRG1* in vFB1.2 also remained significant (logFC +4.0, FDR = 0.011). A model that also included diastolic dysfunction is reported as a sensitivity analysis only (Model C; Figure S1; Tables S6 and S7).

Fluorescent RNA *in situ* hybridization (RNAscope) detected *COL14A1* and *ABI3BP* transcripts in EFE tissue from six patients (Figures 2G and 2H; Figure S2; Table S8; Supplemental Results 2). In two of the control hearts, both genes were detected at fewer nuclei than in any tissue from a patient with EFE, as in the single-nucleus data of the same donors (Figure S2; Table S8).

### An independent-cohort proteome confirms the matrix expansion

We measured the left-ventricular proteome in an independent cohort of patients with EFE (5 left-ventricular samples from 3 patients with EFE and 3 pediatric controls). The upregulated set was dominated by extracellular matrix proteins (Figure 3A). The fibril-forming collagens and their organizers increased together, including COL1A1, COL1A2, and COL3A1, with the two largest increases in dermatopontin (DPT; log2 fold change of +8.7, FDR 0.010), which accelerates collagen fibril formation,^26^ and ABI3BP (+5.9, FDR 0.010), an extracellular matrix protein that signals through integrin β1.^27^ *ABI3BP* is one of the three genes that define the non-canonical collagen program. Of the other two, COL14A1 showed the same trends but did not reach statistical significance in this sample (+2.7, FDR 0.12), whereas COL21A1 was lower in EFE at the protein level (−2.5, FDR 0.041). To test whether fewer cardiomyocytes explained the matrix increase, we adjusted the model for cardiomyocyte content (the mean abundance of 18 cardiomyocyte-specific proteins); fold changes were essentially unchanged, and cardiomyocyte content did not differ between groups (Wilcoxon *P* = 0.39; Figure 3C; Supplemental Results 3).

**Figure 3.**
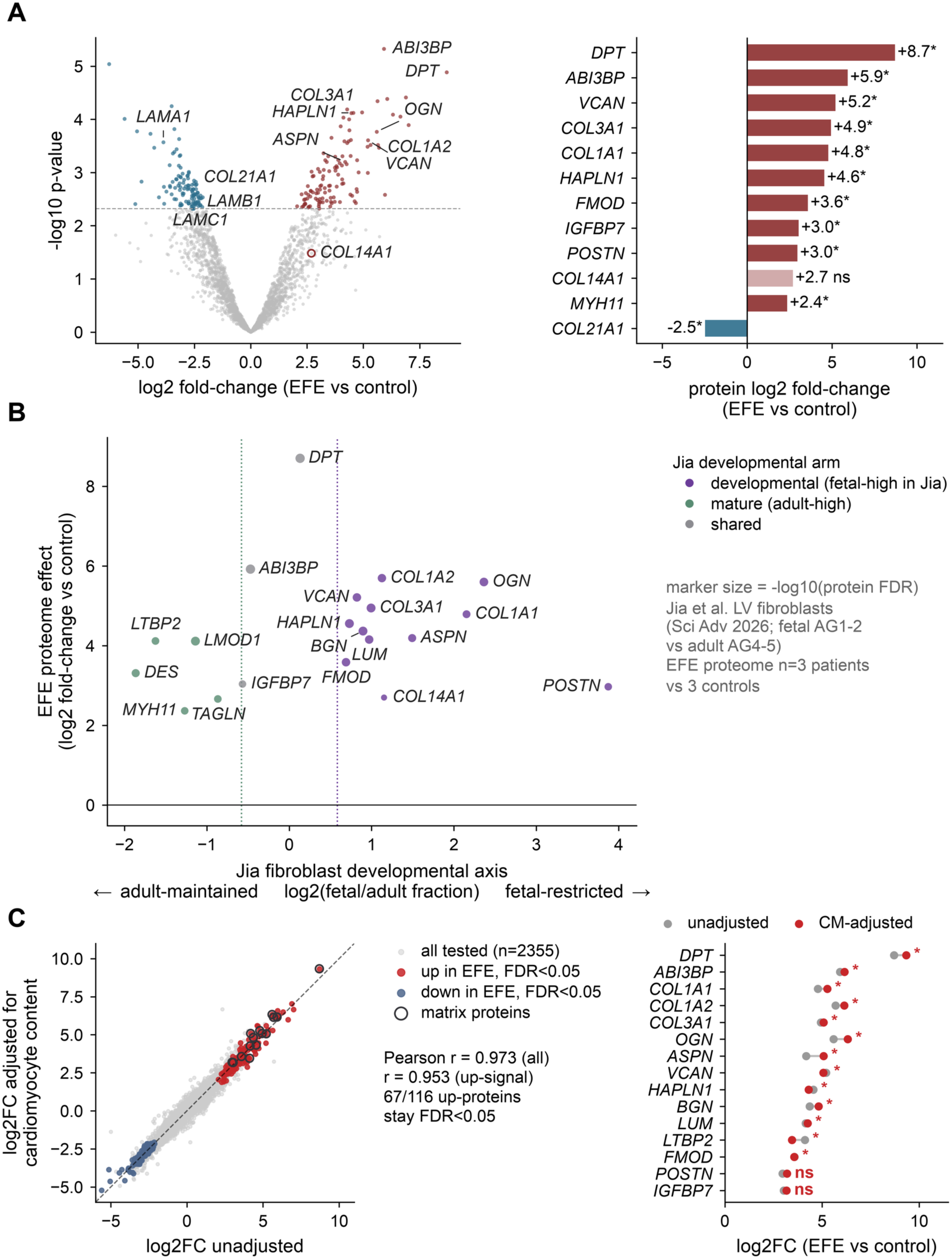
An independent-cohort proteome confirms the matrix expansion and its developmental skew. Label-free quantitative proteomics of left-ventricular tissue from a separate cohort (5 samples from 3 patients with EFE, two of whom contributed paired primary and secondary resections, and 3 controls) was analyzed using patient-blocked limma. Two of the controls were also single-nucleus donors, sampled from different tissue blocks. (**A**) Differential protein abundance (EFE versus control). Left: of 2355 quantified proteins, 228 differed at a 5% false discovery rate, with 116 higher and 112 lower in EFE; the fibril-forming collagens and their organizers rise together, with the largest effects at DPT and ABI3BP, whereas the basement-membrane laminins LAMA1, LAMB1, and LAMC1 move in the opposite direction. Right: protein log₂ fold change of the matrix proteins nominated by the single-nucleus data (asterisk, FDR < 0.05; ns, not significant). (**B**) Developmental skew of the upregulated proteome. Each detected protein is scored by its fetal-to-adult fibroblast ratio in the developmental reference of healthy hearts (Jia et al.^28^). Fetal-high proteins are over-represented among the 116 upregulated proteins relative to the rest of the detected proteome (30% versus 16%; Fisher odds ratio 2.3, *P* = 3.7 × 10⁻³). Twelve of the proteins shown, among them the collagens, fall on the fetal-high arm; DPT, ABI3BP, and IGFBP7 are shared; and the contractile proteins DES, LMOD1, MYH11, and TAGLN, with LTBP2, fall on the adult-high arm. (**C**) Cardiomyocyte-content adjustment. Left: fold change of every quantified protein before (x axis) and after (y axis) the adjustment. Right: the 15 matrix proteins, unadjusted (gray) and adjusted (red). Re-fitting the differential model with a cardiomyocyte-identity proxy leaves fold changes essentially unchanged (Pearson r = 0.973 overall, 0.953 across up-proteins), and the proxy itself does not differ between groups (Wilcoxon *P* = 0.39). With the added covariate, 67 of 116 up-proteins and 13 of the 15 matrix proteins shown remain significant (asterisks, FDR below 0.05 after adjustment). The matrix elevation is not a passive consequence of reduced cardiomyocyte content. Data source: independent-cohort EFE proteomics (this study).

### Mural-fibroblast trajectory and the endocardial-endothelial transitional state

To examine relationships among the expanded mesenchymal states, we ordered mural and fibroblast nuclei along a pseudotemporal trajectory. An explicit endothelial-to-mesenchymal ordering was obtained when endocardial endothelial cells (EC7.0) were imposed as the root (Figure 2E). Because pseudotemporal rooting is sensitive to the selected starting cluster, these orderings do not establish directionality (Figure S3).

As expected, EC7.0 was endocardial, expressing the endocardial marker *NPR3*, and it also co-expressed mesenchymal and EndMT-associated genes (*POSTN*, *INHBA*, *BMPER*, *CDH11*), consistent with an endothelial state undergoing mesenchymal transition (Figure 2F; Figure S4; Supplemental Results 4).

### Cardiomyocytes de-differentiate toward an immature state

In EFE, cardiomyocytes (vCM1/vCM2) carried a signature of de-differentiation relative to controls that was robust to adjustment for age and sex (Figure S5A). The mature-cardiomyocyte marker *HOPX* was lost. A set of non-canonical genes not part of the mature cardiomyocyte program was gained, including the microtubule-associated *MAP2*, the doublecortin-like kinase *DCLK1*, and the neurotrophin receptor *NTRK3* (Supplemental Results 5).

### Cell-cell signaling and the NRG–ERBB4 axis

CellChat analysis of cell signaling identified that NRG-family signaling to cardiomyocytes was more extensive in EFE than in controls (46 versus 22 inferred interactions; Table S9), and that NRG1 signaling to cardiomyocytes was inferred only in EFE. Most of the inferred signaling strength came from cardiomyocyte-derived NRG2 signaling to ERBB4, with a smaller component from vFB1.2-derived NRG1 to cardiomyocyte-ERBB4. A pseudoreplication-aware per-donor test (Supplemental Methods) confirmed that vFB1.2-derived NRG1 signaling was EFE-specific and driven by the ligand rather than by a receptor increase. Cardiomyocyte NRG2 was also inferred to signal to ERBB4 on vFB1.2 in EFE only, and the per-donor test supported this axis (one-sided *P* = 0.003; Table S10), with both genes higher in EFE after adjustment for age and sex. Beyond this paracrine signal, vFB1.2 upregulated both *NRG1* and its own receptor *ERBB4* (logFC +5.2, FDR < 0.001, retained after adjustment for age and sex; Figures 4A and 4E), raising the possibility of an autocrine component.

**Figure 4.**
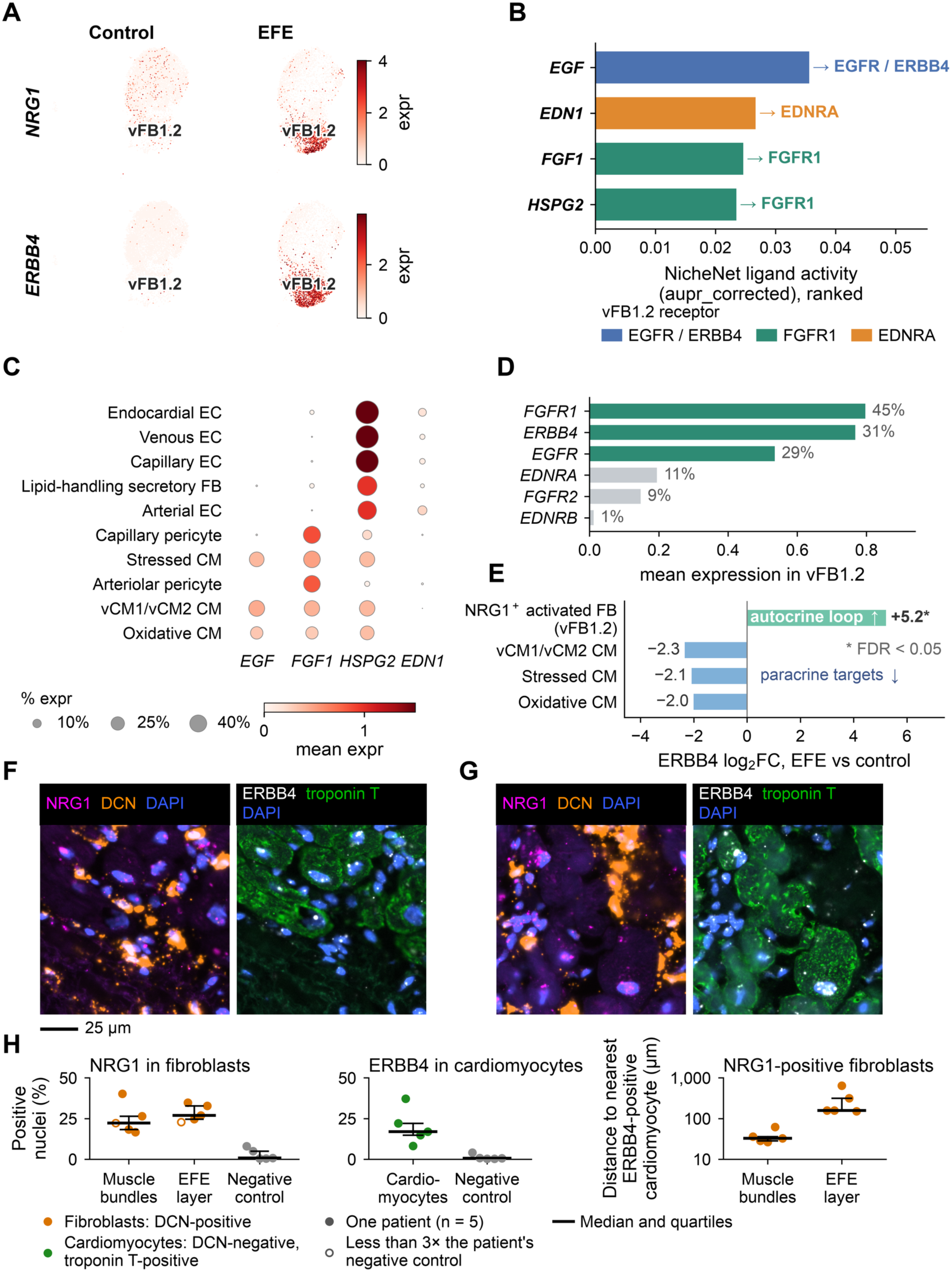
The *NRG1*⁺ activated fibroblast and its signaling inputs. (**A**) *NRG1* and *ERBB4* expression on the fibroblast UMAP, control versus EFE: both are upregulated in the disease-expanded vFB1.2 cluster and nearly absent in control, consistent with an autocrine component alongside the paracrine fibroblast-to-cardiomyocyte NRG1 signal. (**B**) NicheNet-prioritized upstream regulators of the vFB1.2 program that have a receptor expressed by vFB1.2, ranked by ligand activity (aupr_corrected) and colored by receptor: *EGF* (→ *EGFR*/*ERBB4*), *EDN1* (→ *EDNRA*), and the *FGFR1* ligands *HSPG2* and *FGF1*. NicheNet prioritizes ligands by rank rather than by effect size. (**C**) Cellular sources of these ligands (dot size = % expressing, color = mean expression): *EGF* from cardiomyocytes, *FGF1* from pericytes and stressed cardiomyocytes, and *HSPG2* and *EDN1* from endothelium. (**D**) Receptor expression in vFB1.2 (incoming signal): *ERBB4*, *FGFR1*, and *EGFR* are strongly expressed whereas *EDNRA* is low. Thus, *EGF*/*ERBB4* and FGF/*FGFR1* are the best receptor-supported axes. (**E**) The *NRG1* receptor *ERBB4* is up-regulated on the *NRG1*⁺ activated fibroblast vFB1.2 (logFC +5.2, FDR < 0.05, retained after adjustment for age and sex), a candidate autocrine loop, while it is reduced, non-significantly, on its cardiomyocyte paracrine targets (vCM1/vCM2, stressed vCM3, and oxidative vCM4; logFC −2.0 to −2.3). (**F**, **G**) RNA *in situ* hybridization of a tissue block of one patient (patient 3 of Table S8): (**F**) the EFE layer at its border to the muscle; (**G**) muscle bundles with invading fibrosis. Left picture of each pair: *NRG1* (magenta), *DCN* (orange), and DAPI (blue). Right picture: *ERBB4* (white), troponin T antibody (green), and DAPI. Each picture is 125 µm wide; scale bar, 25 µm. (**H**) Left: share of fibroblasts (*DCN*-positive nuclei) with at least one *NRG1* dot, in the muscle bundles (median 22%, range 17 to 40) and in the EFE layer (median 27%, range 23 to 35). Middle: share of cardiomyocytes (*DCN*-negative nuclei with troponin T around them) with at least one *ERBB4* dot (median 17%, range 8 to 37). Right: distance from an *NRG1*-positive fibroblast to the nearest *ERBB4*-positive cardiomyocyte, nucleus to nucleus, as the median per patient (muscle bundles: median 33 µm, range 27 to 62; EFE layer: median 157 µm, range 152 to 642; logarithmic axis). One circle per patient (n = 5). Open circles: less than 3 times the share on the patient’s negative-control section. Bars: median and quartiles. A sixth patient is not included because its *DCN* signal did not allow cell classes (Table S8). *NRG1* dots were also found in 21% of cardiomyocyte nuclei and *ERBB4* dots in 10% of fibroblast nuclei (medians; Table S8). Fibroblasts drawn at random from the same areas lay at nearly the same distance from an *ERBB4*-positive cardiomyocyte as the *NRG1*-positive ones (Table S8).

To nominate upstream regulators of the vFB1.2 program, we used NicheNet, focusing on ligands whose receptors are expressed by vFB1.2 (Figure 4B; Table S11). *EGF* (through *EGFR*/*ERBB4*) and the *FGFR1* ligands *FGF1* and *HSPG2* were prioritized and were the best receptor-supported inputs (Figures 4C and 4D).

To localize *NRG1* and *ERBB4* in tissue, we stained sections from the same six patients for *NRG1*, *ERBB4*, and the fibroblast marker *DCN* by RNA *in situ* hybridization, combined with immunofluorescence for cardiac troponin T (Figures 4F through 4H; Figures S6 and S7; Table S8). *NRG1* transcripts were detected in a median of 22% of fibroblast nuclei in the muscle bundles and 27% in the EFE layer, against 0.8% of nuclei in any compartment on the negative-control sections. *ERBB4* transcripts were detected in 17% of cardiomyocyte nuclei (negative control 0.6%). Neither transcript was confined to one cell class: *NRG1* was also detected in 21% of cardiomyocyte nuclei and *ERBB4* in 10% of fibroblast nuclei (Supplemental Results 6). In the muscle bundles, *NRG1*-positive fibroblasts lay a median of 33 µm (range 27 to 62) from the nearest *ERBB4*-positive cardiomyocyte, measured between nuclei (Figure 4H). In two of the control hearts, both infants, *NRG1* and *ERBB4* were detected at similar or higher frequencies (Table S8).

### The disease-defining states map onto fetal cell identities

Using a fetal-to-adult atlas of healthy hearts^28^ as the developmental reference, we integrated the four disease-associated states with this reference. Three of the four states resolved onto fetal neighbors; SMC2 was the exception (Table S12). The independent-cohort proteome carries the same developmental skew. Scoring each protein by its fetal-to-adult fibroblast ratio in this reference, fetal-high proteins were over-represented among the 116 upregulated proteins relative to the rest of the detected proteome (30% versus 16%, Fisher odds ratio 2.3, *P* = 3.7 × 10⁻³; Figure 3B).

To place the *NRG1* program of vFB1.2 on a developmental axis, we quantified the fraction of LV fibroblasts expressing *NRG1* and *PIEZO2* across the fetal-to-adult atlas of healthy hearts^28^ (Figure 5A). Both genes are restricted to fetal life in healthy hearts. In the age-matched infant window (under two years, five EFE and five control donors), EFE fibroblasts maintained both genes at fetal-range frequencies. *PIEZO2* reached 29% in EFE versus 4% in controls (+25 percentage points, Mann–Whitney *P* = 0.008) and *NRG1* reached 18% versus 4% (+14 points, *P* = 0.032). The *PIEZO2*-positive share of the activated fibroblast remained elevated after adjustment for age and sex (+16.1 points, *P* = 0.039), although the *NRG1*-positive share did not (+11.1 points, *P* = 0.086; Supplemental Results 7).

**Figure 5.**
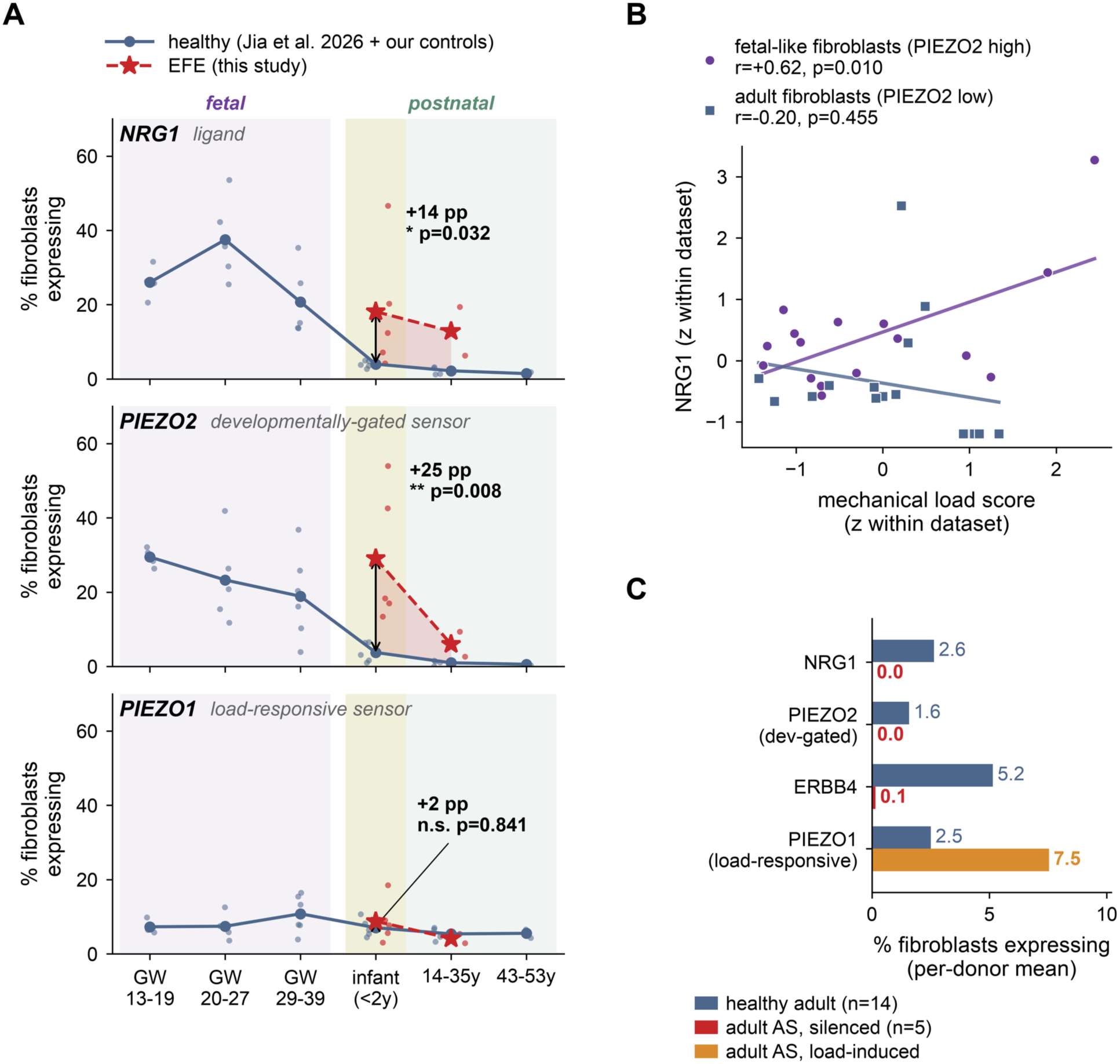
*NRG1* marks a fetal fibroblast program gated by developmental stage. Under isolated afterload, the *NRG1*⁺ fibroblast program is engaged only in a fetal-like cell state; adult aortic stenosis provides the comparator in which loading is present but the fetal state is absent (adult HFpEF, in which the program is engaged, is shown in Figure 6). (**A**) A mechanosensor and ligand program restricted to fetal life in healthy hearts persists in the EFE fibroblast. Fraction of left-ventricular fibroblasts expressing each gene across the fetal-to-adult lifespan of healthy hearts (slate; Jia et al.,^28^ with this study’s pediatric controls merged into the postnatal bins), with this study’s EFE fibroblasts overlaid at their matched ages (crimson). Points show individual donors; lines join the donor means of each age bin. Rows, top to bottom: the ligand *NRG1*, the developmentally gated sensor *PIEZO2*, and the load-responsive sensor *PIEZO1*. In healthy hearts, *NRG1* is detected in 21% to 37% of fetal fibroblasts and in 1% to 2% of adult fibroblasts, and *PIEZO2* in 19% to 29% and in about 1%, whereas *PIEZO1* does not decline. Shading marks the age-matched infant window (under 2 years; 5 EFE and 5 control donors), and arrows indicate the EFE-minus-control gap in percentage points with Mann–Whitney P. Both developmentally gated genes remain at fetal-range frequencies in EFE (*PIEZO2* +25 points, *P* = 0.008; *NRG1* +14 points, *P* = 0.032) while the load-responsive *PIEZO1* is unchanged in the same cells (+2 points, *P* = 0.841). One 11-year-old EFE patient falls between bins and is omitted. (**B**) State-by-load interaction across pooled EFE and adult aortic-stenosis fibroblasts (n = 32 donors; 8 EFE and 6 pediatric controls from the primary cohort, and 13 adult controls and 5 aortic-stenosis donors from the adult atlas, after excluding one adult control with fewer than 20 fibroblast nuclei from the z-scored pool). Each donor is scored for a fetal-like state (developmentally gated sensor tier; *PIEZO2*, *TRPV4*, *TRPC6*, and *CAV3*), for mechanical load (load-responsive sensor tier; *PIEZO1*, *ITGB1*, and *KCNMA1*) and for *NRG1*, z-scored within the dataset. Load correlates with *NRG1* in fetal-like fibroblasts (r = +0.62, *P* = 0.010) but not in adult (r = −0.20, *P* = 0.46); state-by-load interaction *P* = 0.040. (**C**) Adult aortic-stenosis silencing magnitude (per-donor fraction expressing, 14 healthy versus 5 aortic-stenosis; Nicin et al.^29^). *NRG1* decreases from 2.6% to 0.0% (*P* = 0.001); *PIEZO2* from 1.6% to 0.02% (*P* = 0.016); and *ERBB4* from 5.2% to 0.15% (*P* = 0.001). By contrast, the load-responsive sensor *PIEZO1* rises from 2.5% to 7.5%, a threefold increase (*P* = 0.003). Data sources: EFE atlas (this study), Jia et al.^28^ developmental reference, and adult aortic stenosis (Nicin et al.,^29^ E-MTAB-11268).

### *NRG1* marks a fetal fibroblast program gated by developmental stage

In adult aortic-stenosis fibroblasts^29^ (14 healthy and 5 aortic-stenosis donors), *NRG1* fell from 2.65% of fibroblasts in healthy hearts to 0.00% in aortic stenosis (Mann–Whitney *P* = 0.001; Figure 5C).

In the same comparison, the load-responsive sensor *PIEZO1* moved in the opposite direction, rising from 2.51% to 7.54% of fibroblasts (*P* = 0.003; Figure 5C). To test whether the fibroblast state governs the response to load, we pooled EFE and adult aortic-stenosis fibroblasts and scored each donor for a fetal-like state, for mechanical load, and for *NRG1* (Figure 5B; Figure S8). Load tracked *NRG1* in the fetal-like fibroblasts (Pearson r = +0.62, *P* = 0.010) but not in the adult fibroblasts (r = −0.20, *P* = 0.46). The state-by-load interaction was significant (*P* = 0.040; Supplemental Results 8).

### The fibroblast program is engaged in adult heart failure with preserved ejection fraction

We used the public single-nucleus dataset of adult HFpEF^30^ (19 HFpEF patients and 24 controls, sequenced in 8 multiplexed pools) and compared HFpEF with control fibroblasts within each pool (Figure 6A). The vFB1.2 signature score was higher in HFpEF fibroblasts in all 8 pools (median difference +0.103, Wilcoxon *P* = 0.008). *NRG1* was expressed in 8.92% of HFpEF fibroblasts compared with 0.60% of control fibroblasts (8 of 8 pools, *P* = 0.008), and *ERBB4* in 0.59% compared with 0.00% (6 of 8 pools, *P* = 0.047).

**Figure 6.**
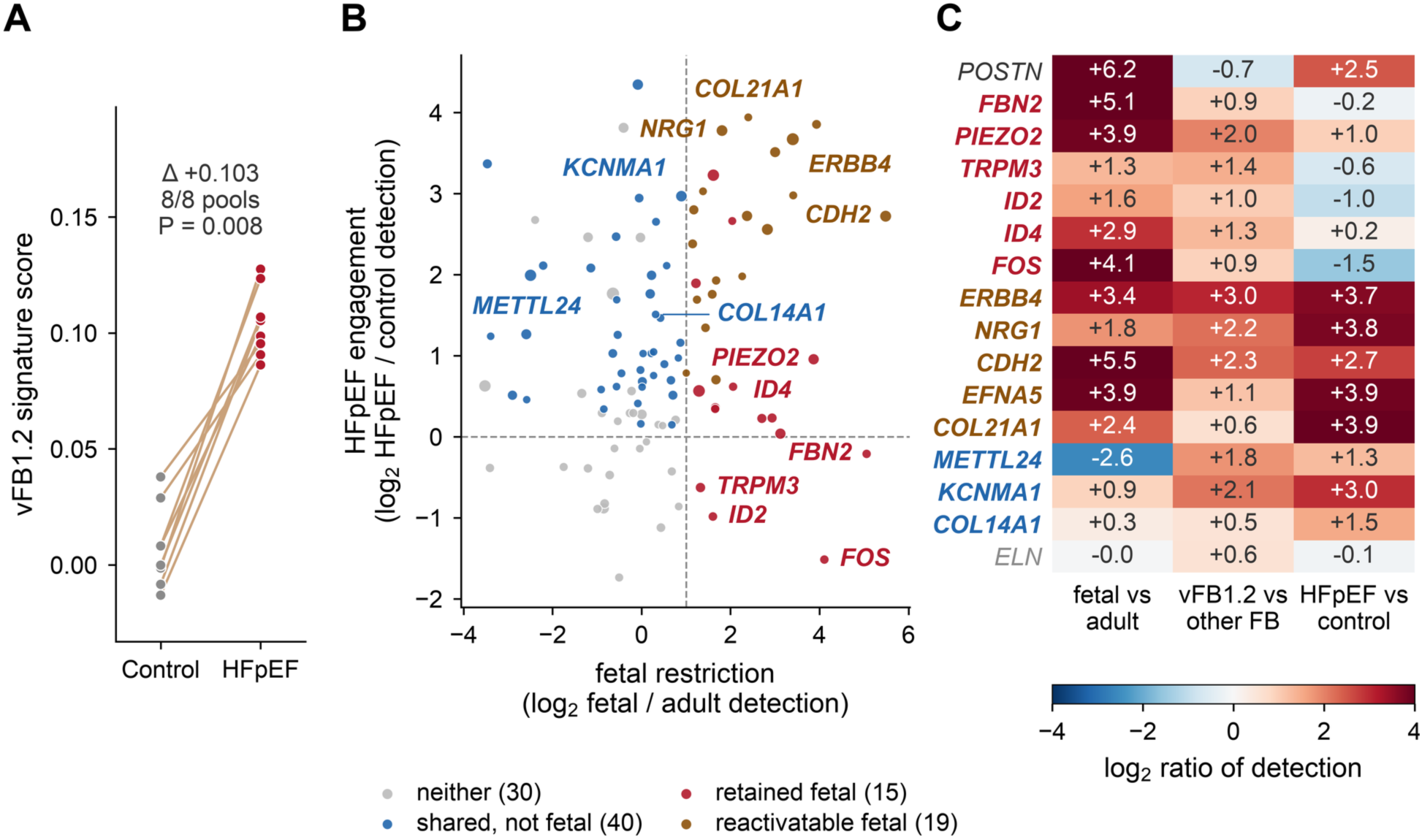
The vFB1.2 program is engaged in adult HFpEF and splits into retained and reactivatable fetal genes. (**A**) Depth-corrected vFB1.2 signature score (mean log-normalized expression of the 83 signature genes minus 120 background genes, pool pseudobulk) in control and HFpEF fibroblasts of the public HFpEF cohort (Hahn et al.^30^; septal endomyocardial biopsy, 19 patients and 24 controls). Each line joins the two arms of one of the 8 multiplexed sequencing pools; the score is higher in HFpEF in every pool (median difference +0.103, Wilcoxon signed-rank *P* = 0.008). (**B**) Fetal restriction, the log2 ratio of fetal to adult detection in healthy left-ventricular fibroblasts (Sim et al.^31^; 3 donors per stage), against HFpEF engagement, the log2 ratio of HFpEF to paired control detection, for the 104 genes raised in vFB1.2. Dashed lines mark the class thresholds (fetal restriction above 1; engagement with *P* < 0.05), color marks the class and point size scales with the vFB1.2 shift. One third of the program is fetal-restricted and about half of those genes re-engage in HFpEF. (**C**) log2 ratio of detection for the genes named in the text, across the healthy fetal-to-adult transition, vFB1.2 against the other pediatric fibroblast states, and HFpEF against paired control. Gene names are colored by class as in (**B**); *POSTN* and *ELN* are shown for contrast: *POSTN* is not raised in vFB1.2, and *ELN* is raised but is neither fetal-restricted nor engaged in HFpEF. The *NRG1* and *ERBB4* axis is reactivated in HFpEF, whereas *TRPM3*, *FBN2*, and *ID2* are retained fetal genes, and *PIEZO2* is higher in HFpEF in 7 of 8 pools without reaching significance. Per-gene values in Table S13.

Using the one public dataset with fetal, child, and adult left-ventricular fibroblasts profiled on a single protocol,^31^ we defined fetal restriction as the log2 ratio of fetal to adult detection and applied it to the 104 genes upregulated in vFB1.2 (Figure 6B; Table S13). Thirty-four of the 104 genes (33%) were fetal-restricted, and of the 59 genes that were also upregulated in HFpEF, 19 were fetal-restricted (Figure 6C; Supplemental Results 9).

### Reverse-signature drug repurposing

To identify perturbations predicted to reverse the mesenchymal program, we queried the vFB1.2, SMC2, and EC7.0 signatures against the LINCS L1000 (L1000CDS2) reverse-signature engine (Table S14). The reversers converged on recognized antifibrotic mechanism classes rather than on any single compound, with contributions from distinct states. These include inhibition of histone deacetylases (HDAC), heat shock protein 90 (HSP90), mitogen-activated protein kinase kinase (MEK), and SRC-family kinases (Figure S9A). The antifibrotic-class compounds reversed the mesenchymal program while leaving the cardiomyocyte signatures untouched, making them cardiomyocyte-sparing (Figure S9B; Supplemental Results 10).

## Discussion

The restrictive diastolic dysfunction imposed by EFE on the left ventricle is a major barrier to durable biventricular repair; yet the underlying molecular substrate is not well understood. This study established an *NRG1*⁺ activated fibroblast (vFB1.2) present in all 8 patients with EFE, and rare in non-diseased control myocardium, as a disease-defining state. EFE is therefore a coordinated, collagen-producing mesenchymal expansion (spanning activated fibroblasts, myofibroblast-like smooth muscle cells, and an endocardial-endothelial transition) with accompanying cardiomyocyte changes, rather than a localized or generalized fibrotic response.

### A non-canonical collagen program is central to EFE

The activated fibroblast and smooth-muscle states converged on a shared collagen program that included *COL14A1* and *HMCN1*. *COL14A1* encodes a FACIT collagen involved in fibril organization, and *COL21A1* encodes a non-fibrillar collagen that was previously upregulated in dilated cardiomyopathy.^32^ Because the cardiac fibrosis literature has focused on fibrillar collagens and matricellular proteins such as periostin and fibronectin,^33^ our findings suggest that the fibroelastic matrix of EFE follows a different pattern, involving non-fibrillar collagens. How this matrix affects myocardial stiffness has not been measured. *In vitro*, dermatopontin, the protein most increased in the EFE proteome, accelerates collagen fibril formation,^26^ and collagen XIV changes the deformability of collagen gels.^34^ Mice lacking dermatopontin have 40% less skin collagen and a 57% lower initial elastic modulus of the skin,^35^ and mice lacking collagen XIV have disorganized cardiac collagen fibrils and dilated ventricles.^36^ An excess of these proteins may therefore alter the mechanics of the collagen network, a candidate mechanism for the increased passive stiffness of the borderline left ventricle.^5,6^

The independent proteomic cohort strengthens this interpretation. Because those samples come from different patients and a separate assay, the fibrillar-matrix expansion is not an artifact of a single cohort or of transcript-level measurement.

### Mural contribution and the endothelial-to-mesenchymal transition

Transcriptomic state alone does not determine the origin of the expanded, collagen-producing population, but our data support two non-exclusive sources. Taken together, the data are consistent with endocardial cells acquiring a secretory, matrix-producing phenotype through an EndMT alongside resident mural and fibroblast sources. This inference is based on the trajectory and prior literature rather than on a demonstrated lineage; lineage tracing will be required to establish the cells of origin and their relative contributions.

This picture is corroborated by a recent single-nucleus and spatial multi-omics study of HLHS-associated EFE,^21^ which identified an EFE-specific endothelial population undergoing EndMT with mesenchymal, collagen-associated expression alongside a reduction in cardiomyocytes. That study emphasized endothelial overabundance and reported no fibroblast overabundance, a finding that may appear to contrast with our mesenchyme-centered model. That study also reported an overabundance of smooth muscle cells, the compartment carrying our largest compositional effect (SMC2, CLR difference +4.2), and its spatial transcriptomic data placed the EFE-specific endothelial populations preferentially adjacent to smooth muscle, an arrangement consistent with the EC7.0 to SMC2 to vFB1.2 ordering that our trajectory infers but cannot localize. In our data, the compositional increase is confined to three transitional states, EC7.0, SMC2, and vFB1.2 (CLR differences of +3.2, +4.2, and +2.9; all BH-adjusted *P* = 0.020), whereas canonical capillary, arterial, and venous endothelium and resident vFB1.0 fibroblasts are unchanged. Both studies therefore locate the expansion in EndMT-derived transitional cells, and the accounts differ only in how that shared population is labeled, not in which cells expand, as our reprocessing of their data shows (Figure S10A; Supplemental Results 11).

### Cardiomyocyte de-differentiation is robust to adjustment for age and sex

Two distinct cardiomyocyte changes emerged that differed after adjustment for age and sex. The first, a coordinated de-differentiation, remained significant after adjusting for age and sex. The second change, depletion of oxidative cardiomyocytes and downregulation of oxidative phosphorylation with a concordant non-significant trend toward reduced *ATP2A2* (SERCA2) and *PLN*, did not retain significance after adjustment for age and sex (Model B). This may be because the control donors were younger than the EFE donors. Pressure-volume analysis in borderline left hearts found increased passive stiffness and no detectable difference in active relaxation.^5^ This agrees with our data, in which the collagen program (*COL14A1*, *COL21A1*, *ABI3BP*) remained significant after adjustment for age and sex, whereas the oxidative changes did not.

### The NRG1–ERBB4 axis is context-dependent

The signaling analysis identified a disease-specific interaction in which vFB1.2 NRG1 was inferred to signal to cardiomyocyte ERBB4. NRG1-ERBB signaling is predominantly cardioprotective in experimental heart failure. ERBB2/ERBB4 knockout mice develop dilated cardiomyopathy,^37^ recombinant NRG1 improved function in a Phase II heart-failure trial,^38^ and ERBB4 activators reduce fibrosis and cardiomyocyte death.^39^ The pathway is, however, context-dependent, with NRG1 inducing hypertrophy and impairing function after myocardial infarction^40^ and sustaining activated fibroblasts,^41^ and circulating NRG-1β rising with heart-failure severity as a compensatory response insufficient to prevent progression.^42,43^

In our data, cardiomyocyte *ERBB4* fell in detection to 46% of nuclei from 84% in controls (Mann–Whitney *P* = 0.009) while it rose in the fibroblasts in the same hearts, a compartment switch that mirrors the cardiomyocyte *Erbb4* loss of murine HFpEF, where restoring Erbb4 signaling is required for the benefit of empagliflozin and liraglutide.^44^ The pseudobulk contrast did not reach significance. The pattern is consistent with either a compensatory fibroblast-to-cardiomyocyte input toward failing cardiomyocytes or a failing signaling axis; expression and co-expression alone cannot distinguish between these or establish causal direction. This would reframe *NRG1* as a marker of an attempted reparative program rather than a target to be blocked, and predict that *NRG1* antagonism is counterproductive, but it requires direct functional testing.

The ligands inferred upstream of the vFB1.2 program act through receptors it expresses, placing the activated fibroblast within a paracrine circuit in which stressed cardiomyocytes and dysfunctional endothelium may contribute to its activation, while the fibroblast produces the matrix and the NRG1 signal. Because NicheNet prioritization is ranking-based, these inputs remain hypotheses that require confirmation of the ligands, the receptors, and their spatial juxtaposition. Cardiomyocyte *NRG2* is a further candidate input, because *NRG2* rose in oxidative cardiomyocytes and *ERBB4* on vFB1.2 in the same hearts, although expression at a single time point cannot show that this signal acts.

### *NRG1* marks a persistent fetal fibroblast program gated by developmental stage

The *NRG1*⁺ activated fibroblast was not unique to EFE, since disease-associated activated fibroblast states are well described across dilated and other genetic cardiomyopathies.^23,45,46^ What distinguished the *NRG1*⁺ fibroblast here was that part of its program is restricted to fetal life in healthy hearts. The comparison with adult aortic stenosis, the biventricular pressure-loaded lesion most anatomically like the EFE ventricle, showed that isolated adult afterload does not induce the program. In adult HFpEF, in contrast, the vFB1.2 signature was higher in every sequencing pool and fibroblasts re-expressed *NRG1* and *ERBB4*. The program is therefore associated with impaired ventricular filling at preserved ejection in both infants with EFE and adults with HFpEF and is not a generic marker of fibroblast activation. The developmental argument rests on the retained fetal genes. *TRPM3*, *FBN2*, and *ID2* were fetal-restricted, upregulated in vFB1.2 and not re-expressed in HFpEF, and *PIEZO2* was higher in HFpEF fibroblasts in 7 of 8 pools without reaching significance.

### Candidate circulating markers

NRG1 is the candidate circulating readout of the activated fibroblast state itself. It was the defining marker of vFB1.2 (Figure 1C), and it is shed into plasma, where circulating NRG-1β already tracks heart-failure severity.^42^ We did not measure NRG1 in plasma, and its plasma pool integrates endothelial and extracardiac sources. In tissue, *in situ* hybridization did not show *NRG1* to be restricted to fibroblasts, and EFE was not separable from diastolic dysfunction in our cohort. Therefore, whether circulating NRG1 reflects the presence of this cell state requires validation in matched patient tissue samples and correlation with echocardiographic or invasive measures of diastolic function.

### Limitations

The cohort comprised 8 EFE and 6 control hearts that differed in age (EFE older, median 1.2 versus 0.2 years; *P* = 0.045), with control tissue drawn largely from young infants. The control samples were transmural, whereas the EFE samples were the resected lesion with adjacent myocardium, so part of the compositional difference, such as the loss of cardiomyocytes, may reflect the layer sampled. *NRG1* was nonetheless detected in a similar share of fibroblasts in the muscle bundles as in the EFE layer (median 22% and 27%; Figure 4H). Because EFE is rare, the cohort is small, limiting statistical power for the less abundant cell states. The ventricular loading comparison relies on a single external cohort of adults with aortic stenosis, which differs from the EFE ventricle in age, chamber remodeling, disease duration, and loading, so developmental stage and adult disease context are not fully separable in that comparison. More fundamentally, EFE could not be separated from diastolic dysfunction in this cohort. Five of the eight patients had diastolic dysfunction, two of the other three were classified from a pressure measured 7 and 16 months after the resection, and the control donors were not catheterized. A model that also included diastolic dysfunction (Model C) is therefore reported as a sensitivity analysis only, and which changes belong to the lesion and which to the loading state remains open. Diastolic dysfunction was defined by end-diastolic pressure, which cannot by itself separate a stiff ventricle from an overloaded one, and pressure-volume analysis was not part of this study. The mechanistic relationships, including the compensatory NRG1–ERBB4 model, are inferred from expression and signaling probabilities rather than from perturbations. The *in situ* hybridization covered six patients with EFE and two of the control hearts, and it assigned transcripts to the nearest nucleus without a stain for cell borders. Because EFE tissue was sampled at surgery, at a median age of 1.2 years, an earlier inflammatory phase cannot be excluded.

## Conclusion

The diastolic dysfunction caused by EFE is a major barrier to durable biventricular repair, and our data describe the cellular programs of this lesion. EFE is not localized endocardial fibrosis but rather a coordinated, matrix-producing mesenchymal program centered on a non-canonical collagen signature (*COL14A1*, *COL21A1*, and *ABI3BP*) and an *NRG1*⁺ activated fibroblast that carries a fetal fibroblast program. Accordingly, we nominate antifibrotic, cardiomyocyte-sparing, and NRG1-sparing strategies for experimental validation to relieve diastolic dysfunction that limits biventricular repair and to complement the repeated surgical resections these patients now depend on.

## Article Information

## Non-standard Abbreviations and Acronyms

BH: Benjamini–Hochberg
CLR: centered log-ratio
EFE: endocardial fibroelastosis
EndMT: endothelial-to-mesenchymal transition
FACIT: fibril-associated collagen with interrupted triple helices FDR false discovery rate
HFpEF: heart failure with preserved ejection fraction HLHS hypoplastic left heart syndrome
logFC: log2 fold change
LV: left ventricle or left ventricular
LVEDP: left-ventricular end-diastolic pressure

## Acknowledgments

We thank Stephen P. Sanders, MD, for his support in interpreting this data in the context of fetal development. Slides were scanned at the Neurobiology Imaging Facility at Harvard Medical School, which is supported in part by NINDS P30 Core Center grant NS072030. Parts of the analysis code were written or revised with the assistance of an AI coding assistant (Claude, Anthropic); the authors reviewed, ran, and checked all code and take responsibility for the analyses.

## Supplemental Material

Supplemental Methods; Supplemental Results; Figures S1–S11; Tables S1–S20; References 47–81

## Figure Legends

Throughout: 8 EFE donors (hypoplastic left heart to critical aortic stenosis spectrum; left ventricular myocardium obtained at recruitment surgery) and 6 pediatric non-failing control donors; 37 028 nuclei; 33 cell states. Differential abundance: per-donor centered log-ratio (CLR), Wilcoxon rank-sum, Benjamini–Hochberg-adjusted. Differential expression: patient-level pseudobulk edgeR, primary Model A (∼condition), with robustness assessed in Model B (+age+sex); Model C (+diastolic dysfunction+age+sex) is a sensitivity analysis. Effect sizes are directional. Gene symbols are italicized.

