## Supplemental Material for "A barrier to biventricular repair: An *NRG1*⁺ fibroblast and non-canonical collagen program in endocardial fibroelastosis"


#### Contents


Supplemental Methods: 1. Human samples; 2. Single-nucleus RNA sequencing; 3. RNAscope *in situ* hybridization and immunostaining; 4. Quality control, integration, and clustering; 5. Cell-identity scoring; 6. Differential abundance analysis; 7. Differential gene expression; 8. Cell-cell communication analysis; 9. Donor-level interaction test; 10. Upstream ligand (NicheNet) analysis; 11. Trajectory analysis; 12. Adult aortic-stenosis and developmental-reference analyses; 13. Comparison with adult HFpEF; 14. Independent-cohort proteomics; 15. Reverse-signature drug repurposing; 16. Statistics and reproducibility; 17. Reanalysis of a published EFE multiome.

Supplemental Results, each section ending with the discussion of its topic: 1. Study cohort and single-nucleus atlas; 2. A mural and fibroblast collagen-matrix program is central to EFE; 3. An independent-cohort proteome confirms the matrix expansion; 4. Mural-fibroblast trajectory and the endocardial-endothelial transitional state; 5. Cardiomyocytes de-differentiate toward an immature state; 6. Cell-cell signaling and the NRG–ERBB4 axis; 7. The disease-defining states map onto fetal cell identities; 8. *NRG1* marks a fetal fibroblast program gated by developmental stage; 9. The fibroblast program is engaged in adult heart failure with preserved ejection fraction; 10. Reverse-signature drug repurposing; 11. A published EFE multiome reprocessed with our states.

Supplemental Figures S1 to S11, with legends; Supplemental Tables S1 to S20 (separate Excel files); Supplemental References.

### Supplemental Methods

#### 1. Human samples

We obtained ventricular myocardial tissue from 8 children with EFE spanning the hypoplastic left heart to critical aortic stenosis spectrum and from 6 pediatric non-failing control donors. EFE tissue, which would otherwise have been discarded, was obtained during surgical EFE resection performed at the time of LV recruitment surgery. It was collected with written informed parental consent and patient assent (where applicable) under Boston Children’s Hospital Institutional Review Board protocol P00026224 (approved 8 August 2017). Tissue for RNA *in situ* hybridization came from six patients with EFE under the same protocol and consent; one of them was also a donor of the single-nucleus data. Non-failing control tissue was obtained under Boston Children’s Hospital Institutional Review Board protocol 10-08-0404 (approved 11 November 2010). Control tissue was a transmural sample of the left ventricular free wall, collected postmortem and flash frozen (Table S1). We recorded diagnoses and, when available, hemodynamic and echocardiographic indices of diastolic function from the clinical record. Diastolic dysfunction was defined as a left-ventricular end-diastolic pressure (LVEDP) of 13 mmHg or higher at the last catheterization that entered the left ventricle before the resection that supplied the tissue (5 patients) or, when no such study existed, at the preoperative case conference (1 patient). Two patients had no left-ventricular pressure before the resection; they were classified as without diastolic dysfunction because LVEDP was 12 and 10 mmHg at the first catheterization that entered the left ventricle after it (7 and 16 months later, respectively). Control donors had no catheterization.

Clinical variables were abstracted from the de-identified operative notes, catheterization reports, cardiac MRI reports, cardiac CT reports, and case-conference summaries of the eleven patients with endocardial fibroelastosis, eight in the single-nucleus atlas and three in the proteomics cohort (Table S1). The anatomic diagnosis, associated lesions, circulation at sampling, and repair pathway were read from each patient's reports. Each patient was summarized at the last catheterization entering the left ventricle before the resection that supplied the tissue, and at the last cross-sectional study before that resection, with the interval to each given in days. The sampling resection is the first EFE resection, or the last one when the donor metadata records that the sequenced specimen came from a re-resection. When no pre-resection catheterization entered the left ventricle, the documents preceding that resection were read again for a stated left ventricular pressure, and the source of every end-diastolic pressure is named in the table. Catheterizations after the resection are reported in their own columns. Native T1 and extracellular volume were measured on the inner third of the wall from the MOLLI maps of the study before the resection, with the measured hematocrit. The endocardial late-enhancement index came from the same re-analysis. Time is expressed as day of life. The control donors of both arms had no catheterization or cross-sectional imaging available.

#### 2. Single-nucleus RNA sequencing

We isolated nuclei from frozen left ventricular myocardium and processed them for single-nucleus RNA sequencing using the same Seidman laboratory pipeline as in the reference cardiac atlas, as detailed in the supplementary methods of Reichart et al.[23] We prepared single-nucleus libraries on the 10x Genomics Chromium platform using 3' gene-expression chemistry (v3), sequenced them on Illumina NovaSeq 6000, and aligned and counted reads with Cell Ranger 6.1.0 (8.0.1 for the libraries of EFE-4, C-3, and C-4) against the GRCh38 reference, including intronic reads to capture nuclear (pre-mRNA) transcripts. Ambient RNA was removed from each library with CellBender (remove-background),[47] the filtered matrices were imported into Seurat with scCustomize, and doublets were scored with SOLO before the libraries were merged.

#### 3. RNAscope *in situ* hybridization and immunostaining

##### Tissue and staining

We stained cryosections (8 µm) of fresh-frozen left ventricular myocardium from six patients with EFE (one tissue block per patient) with the RNAscope Multiplex Fluorescent Reagent Kit v2 (Advanced Cell Diagnostics, Bio-Techne) in the protease-free fresh-frozen workflow, on all slides including the control slides, after fixation in 4% paraformaldehyde for 1 hour at 4 °C. Each slide carried two sections. The first received probes for *NRG1* (Opal 570), *ERBB4* (Opal 650), and *DCN* (Opal 780; Akoya Biosciences), followed by immunofluorescence for cardiac troponin T (mouse monoclonal anti-cardiac troponin T, clone 13-11, Invitrogen MA5-12960, 1:100, overnight at 4 °C; goat anti-mouse Alexa Fluor

Plus 488, Invitrogen A32723, 1:500, 1 hour). The second received probes for *ABI3BP* (Opal 570), *COL14A1* (Opal 650), *DCN* (Opal 520), and *NPR3* (Opal 780); *NPR3* is not reported. A second slide of each block carried the positive-control probes (*POLR2A*, *PPIB*, *UBC*) on one section and the negative-control probe (*dapB*) on the other; both received the secondary antibody without the primary antibody. Nuclei were stained with DAPI. Left ventricular sections from two of the control hearts, taken from other blocks of the same donors, were stained and analyzed in the same way; one had no control slide of its own and was read against the negative control of the other. Table S19 lists probes, dyes, and antibodies.

#### Imaging

The Neurobiology Imaging Facility at Harvard Medical School scanned whole sections on an Olympus VS200 slide scanner (20× objective, numerical aperture 0.8; 0.325 µm per pixel) in five channels, with the same exposure times for all slides, control slides included.

#### Quantification

We analyzed the stored camera counts with Python code (see Data availability in the main text). We segmented nuclei on the DAPI channel with StarDist[81] and detected the signal dots of a probe as local intensity maxima after band-pass filtering. We excluded autofluorescent granules, which appear in both probe channels. A nucleus was positive for a transcript when at least one dot lay within 6 µm of its center and nearer to it than to any other nucleus. The negative-control section of each block, analyzed in the same way, gave the background, and we report a transcript as detected in a patient when the fraction of positive nuclei was at least 3 times that background. The patient was the unit of analysis;

we did not pool nuclei across patients. These rules and their thresholds were fixed before *NRG1* or *ERBB4* dots were counted on the stained sections (Table S20). The cell classes, the *DCN* threshold, and the exclusion of one patient, described below, were set afterwards, with the first results in view.

#### Tissue regions

One investigator (D.D.-G.) outlined the EFE layer and named the remaining tissue on images that showed DAPI, troponin T, and *DCN* but not *NRG1* or *ERBB4*. We analyzed two regions: the EFE layer, and the muscle bundles with invading fibrosis beneath it. Vessels, named in two patients, enter the counts over all tissue only. Folds and loose fragments were excluded, as were patches of tissue with almost no *DCN* signal (0.1 to 3.5% of the nuclei in a block), where a negative result cannot be told from failed hybridization. According to the manufacturer, dense tissue may need stronger or longer target retrieval when the protease step is omitted. In the three patients in whom the EFE layer could be located on the control slide (patients 2, 3, and 6), the positive-control probes were detected in the layer above background but at 0.12 to 0.67 times their share in the muscle bundles of the same section (Table S20), so the shares of positive nuclei in the EFE layer may be underestimates.

#### Cell classes

We classified each nucleus by the signal at it. A nucleus was *DCN*-positive, and classified as a fibroblast, when the *DCN* signal within 2 µm of it reached the 95th percentile of the same readout among the nuclei of the second section of the same slide, on which that channel carried the *NPR3* probe (3,949 to 11,111 counts by patient). A *DCN*-negative nucleus with troponin T around it, outside the EFE layer, was classified as a cardiomyocyte. In one patient (patient 2), the *DCN* probe added almost nothing to that channel: 6.9% of its nuclei reached the threshold, against 5% on the second section by construction (16 to 53% in the other five patients). Its nuclei could not be classified; it is listed in Table S8 and is not part of the summaries by cell class. We required at least 3 times the share of the second section (1.4 times in patient 2; 3.2 to 10.6 times in the others); this rule was set after the data had been seen.

#### Distance

For every *NRG1*-positive fibroblast we measured the distance, center-to-center, from its nucleus to the nucleus of the nearest *ERBB4*-positive cardiomyocyte, and took the median per patient and tissue region. As a reference, we shuffled the *NRG1* calls 1,000 times among the fibroblasts of the same region within squares of 260 µm.

#### Second section

*ABI3BP* and *COL14A1* were analyzed like *NRG1* and *ERBB4*, over all counted nuclei of the section. No cell classes were assigned: on this section the *DCN* probe is in the green channel, where the tissue's own fluorescence allowed a call in two patients only.

#### Image display

A script generated all images from the stored counts with linear scaling and the same display limits for all blocks and control slides (Table S20); we did not edit images by hand.

Colors are pseudocolors. The supplementary figures show each camera pixel as $2 \times 2$ image pixels without interpolation; for the main figures these images were reduced to 74% of their size (Lanczos resampling). The whole sections in the right column of Figures S2, S6, and S7 were drawn from the scan at 2.6 µm per pixel and reduced to fit the column (Lanczos resampling). D.D.-G. chose the fields shown with the probe signal in view. The control fields beside them lie at the corresponding place of the control sections of the same block, found by aligning the outlines and the nuclei of the sections.

#### 4. Quality control, integration, and clustering

We processed count matrices in Seurat v5 (SeuratObject v5.0.1).[48] We retained nuclei with 300 to 6000 detected genes, 300 to 18 000 UMIs and less than 1% mitochondrial reads, and removed putative doublets using Solo (solo_score < 0.5).[49] We log-normalized the data (scale factor 10 000), selected 2500 variable features (vst), scaled the data while regressing out UMI count and mitochondrial fraction, and computed 40 principal components. We corrected donor batch effects with Harmony,[50] built a shared-nearest-neighbor graph using the first 21 Harmony dimensions, clustered nuclei with the Louvain algorithm, and embedded them using UMAP. We annotated cell states using state-specific markers (Wilcoxon rank-sum test implemented in presto v1.0.0; positive markers, min.pct = 0.25, adjusted $P < 0.05$), yielding the major cardiac lineages (cardiomyocyte, fibroblast, mural, endothelial, myeloid, and lymphoid), which resolved into 33 cell states (vCM1 and vCM2 were analyzed as a single cluster, vCM1/vCM2; closely related sub-clusters without distinct markers were merged into existing states). Each state is labeled with a functional name and its transcriptomic cluster identifier (for example, the $NRG1^+$ activated fibroblast, vFB1.2, and the synthetic/activated smooth-muscle state, SMC2). These identifiers denote transcriptomic identity rather than developmental lineage. The reported cell-state marker tables (Table S2 and the within-lineage substate-marker tables) exclude mitochondrial, antisense, and ribosomal (*RPL*/*RPS* and *MRPL*/*MRPS*) genes, so the listed markers reflect cell identity rather than translational or ambient load. Differential-expression analyses (edgeR, NicheNet, and reverse-signature drug repurposing) retained all genes. We assessed ambient-RNA contamination with DecontX (celda).[51] Per-state contamination was low (for example, 0.024 for the arteriolar pericyte state), and within-lineage markers derived from decontaminated counts remained unchanged, indicating that the low-complexity and ribosomal-flagged states reflect genuine identity rather than ambient signal.

#### 5. Cell-identity scoring

To test compartment assignment independently of marker curation, per-state pseudobulk profiles for the five states along the endothelial-to-mesenchymal axis were scored using SCIG, which infers cell-identity genes from genomic sequence codes.[52] Discriminating endothelial (*PECAM1*, *CDH5*, *KDR*, *TIE1*, *CLDN5*, *VWF*) and mesenchymal (*COL1A1*, *LUM*, *COL21A1*, *ABI3BP*) identity genes were averaged within each state. As confirmation, we scored the same endothelial and mesenchymal gene sets per cell using AddModuleScore, UCell, and per-gene z-scoring. We tested the resulting gradients across states using Kendall’s correlation and at the donor level using the Friedman test.

#### 6. Differential abundance analysis

Per-donor cell-state proportions were centered log-ratio (CLR)-transformed and compared between EFE and control donors using a two-sided Wilcoxon rank-sum test, with Benjamini–Hochberg (BH) correction applied across states. Because cell-state proportions are compositional, a change in the most abundant population propagates to every other proportion; the CLR transform removes this dependence, so the differences reported here reflect relative shifts within each donor rather than the cardiomyocyte deficit. Effect sizes are reported as the CLR difference and the ratio of mean proportions; the latter is interpreted directionally because of preferential loss of cardiomyocyte nuclei during dissociation. Because the design (8 versus 6 donors) saturates the rank-sum statistic, we report complete donor-level separation in which every EFE donor exceeded or fell below every control donor. At complete separation, the normal-approximation Wilcoxon test yields $P = 0.0024$ (the value reported throughout), whereas the exact two-sided minimum achievable under this design is approximately 0.0007.

#### 7. Differential gene expression

We aggregated counts into patient-level pseudobulk profiles for each cell state and assessed differential expression between EFE and control using edgeR v4.10.1 (limma v3.68.4).[24,25] The pseudobulk approach treats the patient as the unit of replication, thereby avoiding the inflated false-positive rates observed in per-nucleus tests.[53,54] Genes were retained using filterByExpr (min.count = 10). We estimated dispersions with estimateDisp, and fit models with glmQLFit (robust = TRUE). The primary model tested the effect of condition (design ~condition; Model A); a second model also adjusted for age and sex (~condition + age + sex; Model B). Genes were called differentially expressed at FDR $< 0.05$, and the reported log-fold changes and FDR values are from Model A unless otherwise specified. Because the EFE and control donors differed in age ($P = 0.045$), all Model A findings were cross-checked using the age- and sex-adjusted Model B; adjustment removed about 30% of the per-state differentially expressed genes. Because EFE could not be separated from diastolic dysfunction in this cohort, we also fitted a model that included diastolic dysfunction (Model C; ~condition + diastolic dysfunction + age + sex; control donors counted as without) as a sensitivity analysis, with and without the two patients who were classified from a pressure measured after the resection (Figure S1; Tables S6 and S7). We did not use this model to classify genes.

#### 8. Cell-cell communication analysis

Intercellular signaling was inferred separately for each condition using CellChat (v2.2.0.9001)[55] with log-normalized expression and the curated human ligand-receptor database. We computed communication probabilities using a 10% truncated mean (type = truncatedMean, trim = 0.1), which, unlike the default trimean, does not require a ligand to be detected in at least a quarter of a state’s nuclei. We kept the default population.size = FALSE so that cell-state abundance did not scale communication probabilities, thereby avoiding confounding the signaling inference by the large abundance differences between EFE and control states. CellChat communication probabilities are relative, unitless scores comparable only within a single analysis, not calibrated probabilities; we assessed the statistical significance of each interaction using the built-in permutation test rather than the probability magnitude. We aggregated pathway- and ligand-receptor-level interactions, visualized them with the netVisual functions, and then compared the EFE and control connectomes.

#### 9. Donor-level interaction test

Because CellChat pools cells within each condition and cannot provide per-donor statistics, we added a companion test to account for pseudoreplication. For each ligand-receptor pair, we computed, per donor, the product of the mean ligand expression across sender-state nuclei and the mean receptor expression across receiver-state nuclei (restricted to donors with at least 10 sender and 10 receiver nuclei). We compared EFE with control donors using a Mann–Whitney test (one-sided for the EFE enrichment ligand and the axis product, two-sided for the receptor), evaluating the ligand, receptor, and axis product separately. The mechanosensor module was summarized per donor using a Seurat *AddModuleScore* (control set size of 50) across eight stretch- and mechanotransduction-associated genes (*PIEZO2*, *PIEZO1*, *KCNMA1*, *ITGA11*, *TRPV4*, *CAV1*, *TRPC6*, *CAV2*) within each fibroblast state. Enrichment in the activated fibroblast (vFB1.2) relative to the other fibroblast states was tested across donors using a one-sided Wilcoxon signed-rank test, and the EFE-versus-control difference within vFB1.2 was tested using a Mann–Whitney test. For cross-dataset and interaction analyses, we grouped mechanosensor genes into a developmentally gated sensor tier (*PIEZO2*, *TRPV4*, *TRPC6*, *CAV3*) and a load-responsive effector tier (*PIEZO1*, *ITGB1*, *KCNMA1*), with z-scores computed within each dataset; *CAV1* was ambiguous across datasets and therefore excluded from the tiers.

#### 10. Upstream ligand (NicheNet) analysis

Candidate upstream regulators of the vFB1.2 transcriptional program were predicted using NicheNet (nichenetr v2.2.1.1),[56] ranking ligands by predicted regulatory activity (area under the precision-recall and ROC curves) across the vFB1.2 disease genes. Sender-cell expression, ligand-receptor, and ligand-target links were derived from the prior-knowledge networks.

#### 11. Trajectory analysis

Mural, fibroblast, and endothelial nuclei were ordered in pseudotime using Slingshot (v2.20.0)[57] under several rooting hypotheses, including an unconstrained analysis and analyses with an imposed starting cluster, to assess the sensitivity of lineage direction to the chosen root. Gene-expression dynamics along pseudotime were modeled using tradeSeq v1.26.0.[58] RNA velocity was not performed, so directional claims are presented as hypotheses.

#### 12. Adult aortic-stenosis and developmental-reference analyses

Adult aortic-stenosis fibroblasts were obtained from a published human aortic-stenosis single-nucleus atlas[29] (E-MTAB-11268; 9752 fibroblasts from 14 healthy and 5 aortic-stenosis donors). Per-donor fractions of fibroblasts expressing *NRG1*, *ERBB4*, *PIEZO2*, and *PIEZO1* were compared between groups using a Mann–Whitney test, and transcript-level differential expression was computed using pseudobulk edgeR. For developmental reference, we used healthy human left-ventricular fibroblasts spanning fetal to adult life[28] (figshare, doi:10.6084/m9.figshare.31939227) to place *NRG1* and the mechanosensor program on a lifespan axis. The four EFE disease states were assigned to their nearest reference neighbors in a joint Harmony embedding (30 nearest neighbors) with correlation-based mapping used to confirm. This reference comprises 22 healthy left-ventricular donors spanning five age groups: three fetal (gestational weeks 13 to 19, 20 to 27, and 29 to 39; 16 donors total) and two postnatal (14 to 35 years and 43 to 53 years; 3 donors each). For the state-by-load interaction, EFE and adult aortic-stenosis fibroblasts were pooled, and each donor was scored for a fetal-like state (*PIEZO2*, *TRPV4*, *TRPC6*, *CAV3*), mechanical load (*PIEZO1*, *ITGB1*, *KCNMA1*) and *NRG1*, z-scored within the dataset. We tested a linear model of *NRG1* on state, load, and their interaction, adjusting for the dataset, to determine whether fibroblast state governs the loading response.

#### 13. Comparison with adult HFpEF

Public single-nucleus data were analyzed within each study and were not pooled with our cohort, because among healthy adult fibroblasts the occupancy of vFB1.2-like clusters varied 31-fold between datasets after Harmony integration (1.8% to 56.3%) and because chamber is the dominant confounder (healthy atrial fibroblasts carry 4 to 5 times the *NRG1* and *ERBB4* detection of healthy left ventricle). HFpEF data were taken from the Broad Single Cell Portal SCP3342[30] (12 562 fibroblasts, 8 multiplexed pools each containing HFpEF and control patients). The HFpEF samples are ventricular septal endomyocardial biopsies obtained at clinically indicated right heart catheterization, and the controls are septal tissue from unused donor hearts. Cases and controls therefore share a site and sequencing pool, which removes chamber and batch from the comparison, but they come from two procurement routes, and the comparison is septal endomyocardium rather than left-ventricular free wall, so absolute levels are not comparable with free-wall data. Detection fractions (the share of nuclei with at least one transcript) were compared between HFpEF and control within each pool by Wilcoxon signed-rank test ($n = 8$ pools). The signature score is the mean log-normalized expression of the 83 vFB1.2 signature genes minus the mean of 120 random background genes on the pool pseudobulk. Fetal restriction was computed in the apical left-ventricular dataset of Sim et al.[31] (CELLxGENE 99e317c0; 3 fetal, 3 child, and 3 adult donors) as the log2 ratio of median per-donor detection in fetal to adult fibroblasts, each with a 0.1 pseudocount; genes above 1 were called fetal-restricted. A gene was called raised in vFB1.2 when its detection exceeded that of the other fibroblast states of the 14 study donors by log2 0.4 and by 8% of vFB1.2 nuclei (the state contrast that defines the program; the same genes compared as EFE against control fibroblasts at the donor level, 8 against 6, are given in Table S13), and engaged in HFpEF when its paired ratio was above 1 with Wilcoxon $P < 0.05$. Ratios of detection carry a 0.05 pseudocount in numerator and denominator. Code and inputs are in the code repository (analysis/20_adult_cohorts).

#### 14. Independent-cohort proteomics

##### Proteomics sample preparation

The tissue underwent cryogenic pulverization using mortar and pestle immersed in liquid nitrogen. The resulting tissue powder was homogenized in RIPA buffer supplemented with 1% protease inhibitor cocktail. Lysates were proteolyzed using the iST in-solution digestion kit (PreOmics GmbH, Germany) automated on the PreON robot (PreOmics): 50 µg protein sample per 10 µL was added to 40 µL LYSE buffer (PreOmics). The samples were trypsinized for 3 hours as per the manufacturer’s instructions. Eluted peptides were dried in a speed vacuum (Eppendorf Vacufuge) and resuspended in 42 µL LC-load.

#### Mass spectrometry

Mass spectra were acquired on a quadrupole Orbitrap Exploris 480™ coupled to a Vanquish™ Neo UHPLC system (Thermo Fisher Scientific). The peptides were diluted 5-fold using sample loading buffer and 4 µL injections separated using a dual column set-up: a PepMap™ Neo C18 Trap Cartridge, 5 µm, 300 µm X 5 mm (Thermo Fisher Scientific, Cat# 174500); and an Easy-Spray™ PepMap™ Neo C18 Column, 2 µm, 75 µm X 150 mm (Thermo Fisher Scientific, Cat# ES75150PN). The column was heated at a constant temperature of 45 ˚C. The gradient flow rate was 300 nL/min from 5 to 21% solvent B (95% acetonitrile /0.1% formic acid in mass spectrometry-grade water) for 50 min, 21 to 30% solvent B for 10 min, and another 15 min of a 95%-5% solvent B sawtooth wash. Solvent A was 0.1% formic acid in the water. The mass spectrometry analysis was performed using data-dependent acquisition (DDA) and operated in positive mode. Spray voltage was set to 2000 V, funnel RF level at 40, and heated capillary temperature at 275 ˚C. MS1 resolution was set to 120K, and scan range was m/z 375–1500. The ions with charge state of 2-6 were selected for MS2 fragmentation, dynamic exclusion duration was 60 seconds, and intensity threshold was set to 50 000. The total cycle time of the data dependent mode was set to 3 s. MS2 resolution set to 60,000, isolation window was 1.2 m/z, AGC target was standard, maximum injection time was auto, and normalized HCD collision energy was steps of 24, 26, and 28%.

#### Proteomics data analysis

Independent-cohort proteomics were acquired by data-dependent LC-MS/MS from left-ventricular tissue in a separate cohort of EFE patients and non-failing controls (5 samples from 3 EFE patients, two of whom contributed paired primary and secondary resections, and 3 controls). Two of the controls were also single-nucleus donors, sampled from different tissue blocks. Each specimen was prepared and injected once. Raw files were converted to indexed mzML with ThermoRawFileParser (1.4.3)[59] and searched with Sage[60] (release 0.14.7, which reports version 0.14.6). The database was the UniProt human reference proteome (UP000005640, canonical sequences, 20 652 entries), and reversed decoy sequences were generated by Sage. Trypsin specificity (cleavage after lysine or arginine but not before proline) was specified with up to two missed cleavages, peptide lengths of 7 to 30 residues and peptide masses of 500 to 5000 Da. Carbamidomethylation of cysteine (+57.02146 Da) was set as a fixed modification, and oxidation of methionine (+15.9949 Da) and acetylation of protein N-termini (+42.0106 Da) as variable modifications, with at most two variable modifications per peptide. Precursor and fragment mass tolerances were both ±20 ppm, precursor charges of 2 to 6 and precursor isotope errors of −1 to +3 were allowed, and spectra were deisotoped and matched to b and y ions of charge 1 or 2 between m/z 150 and 2000. Peptide-spectrum matches were rescored within Sage by linear discriminant analysis using predicted retention time as an additional feature, with one match reported per spectrum. Label-free quantification used the Sage MS1 algorithm across all eight runs (hybrid peak scoring, summed peak integration, 5 ppm tolerance, spectral-angle threshold 0.7, charge states combined). Peptides were retained at a peptide-level q value of 0.01 or less and only when they mapped to a single protein, so shared peptides were discarded rather than reassigned. Protein abundance in each run was the sum of its unique-peptide intensities, with zero intensities treated as missing, and the 2355 proteins detected in at least three of the five EFE runs and at least two of the three control runs were tested. No protein-level false-discovery filter or minimum peptide number was applied, and 705 of these proteins were quantified from a single unique peptide. Abundances were log2-transformed and quantile-normalized across the eight runs (limma normalizeBetweenArrays) without imputation. Differential abundance was tested with limma (3.68.4),[61] fitting disease group with lmFit and moderated t statistics from eBayes, and blocking on patient with duplicateCorrelation because two EFE patients contributed two resections each. *P* values were adjusted by the Benjamini-Hochberg method across the 2355 proteins. Matrisome membership and enrichment of fetal-versus-adult fibroblasts were assessed against the developmental reference, with fetal-skewed proteins defined by a fetal-to-adult fibroblast expression ratio above 1.5 and their over-representation among upregulated proteins tested by Fisher's exact test. A cardiomyocyte-content proxy, the mean normalized abundance of 18 cardiomyocyte-specific sarcomeric and structural proteins, was added as a covariate to the patient-blocked model to confirm that the matrix elevation was not a compositional artifact.

#### 15. Reverse-signature drug repurposing

For each activated-fibroblast and cardiomyocyte signature, up- and down-regulated gene sets were derived from the edgeR results and queried against the LINCS L1000 database[62] using the L1000CDS2 reverse-signature service (reversal mode) to identify perturbations predicted to oppose each signature. Reversing perturbations were annotated by mechanism of action, and results were interpreted at the level of convergent mechanism rather than by individual compound rank. Because L1000CDS2 scores take few distinct values, the top-ranked reversers of each signature were defined as all perturbations scoring at least as high as the 25th-ranked one, so that tied scores were not split arbitrarily. For EC7.0 and the stressed-cardiomyocyte signature (vCM3), the tied set extended beyond the 50 perturbations the service returns and was truncated at 50.

#### 16. Statistics and reproducibility

Analyses were conducted in R 4.4.3. Tests were two-sided and corrected for multiple comparisons using the Benjamini–Hochberg method. The patient was the unit of analysis for differential abundance and pseudobulk differential expression. Per-nucleus statistics were treated as pseudoreplicated and are not relied on for primary conclusions. Data and code availability is described in the Methods of the main text.

#### 17. Reanalysis of a published EFE multiome

We reprocessed the deposited single-nucleus multiome data from Yu et al.[21] (GSE311511; Cell Ranger ARC filtered matrices and snATAC fragment files of three EFE and three control left ventricles). These hearts come from the same institution and IRB protocol as ours, and no patient contributed to both. EFE hearts of that study were compared only with its controls, and our atlas served only as the reference for naming states. Nuclei were clustered within each compartment, and each cluster was named by the atlas state whose marker profile it correlated with best; a cluster was counted when this name agreed with the label transferred from our atlas to most of its nuclei. Clusters in which more than 45% of nuclei detected the marker panel of a second lineage were excluded as ambient RNA or doublets; the fibroblast panel was not counted in mural clusters and was counted in endothelial clusters only above 60%, so that the mesenchymal programs of SMC2 and EC7.0 did not exclude them. The RNA data were processed in four ways, once with adaptive filters (5 median absolute deviations) and Scrublet doublet scores[63] and three times with the pipeline of our atlas (300 to 6000 genes, 300 to 18 000 UMIs and under 1% mitochondrial reads), with SOLO doublet scores[49] trained on all barcodes before these thresholds, not applied, or trained after them. For chromatin, with the state labels of the run in which SOLO was trained after the thresholds, reads were counted in the ENCODE registry of candidate cis-regulatory elements (version 4, ENCSR800VNX)[64] and summed over the elements overlapping each gene body and 50 kb on either side. Within each EFE heart, each state was compared with the rest of its compartment (log2 ratio with a pseudo-count of 0.5, averaged over the three hearts) against 1000 random sets of nuclei of the same size from the same compartment and heart, with Benjamini–Hochberg correction over 36 tests (18 genes, two states); RNA from the same nuclei was compared as UMIs of the gene per 10 000 UMIs. The registry, genes, states, test, and threshold ($q \leq 0.10$) were fixed before the registry was downloaded. The same contrast was repeated with reads counted in peaks called on these data and in version 3 of the registry (ENCSR487PRC; Table S15). Chromatin of EFE against control hearts was not interpreted, because disease and library quality coincide in these six libraries.

### Supplemental Results

#### 1. Study cohort and single-nucleus atlas

Both groups spanned essentially the same age range, from infancy to adolescence, but the controls were weighted toward the younger end, so the central tendency differed ($P = 0.045$). We therefore included age and sex as covariates in the adjusted models (Models B and C). We identified the disease-associated states described below in all 8 EFE patients (Figure 1D).

The corresponding abundance ratios were large (SMC2 approximately 44-fold, EC7.0 21-fold, vFB1.2 20-fold, vCM4 0.08-fold), although these ratios are influenced by lower recovery of cardiomyocyte nuclei during dissociation and should be interpreted directionally. The expansion was restricted to the activated substate. The parent resident fibroblast (vFB1.0) was unchanged ($P = 0.75$), and the sibling lipid-handling secretory fibroblast (vFB1.1) was not increased.

Here, we used single-nucleus RNA sequencing to define the cellular basis of EFE and found a coordinated, multi-compartment remodeling process rather than localized endocardial fibrosis. The largest and most reproducible changes, an expanded mural and activated-fibroblast compartment and a loss of oxidative cardiomyocytes, separated every EFE patient from every control.

This study has several limitations. All EFE patients were from the HLHS-to-critical-aortic-stenosis spectrum undergoing LV recruitment surgery, so the findings may not generalize to

EFE in other anatomic or hemodynamic contexts. However, an analogous flow-induced endothelial-to-mesenchymal fibroelastic remodeling has recently been described in the right ventricle in pulmonary atresia with an intact ventricular septum,[65] indicating that the underlying process extends beyond the left heart.

#### 2. A mural and fibroblast collagen-matrix program is central to EFE

*KCNMA1* remained significant in vFB1.2 after adjustment for age and sex (logFC +3.8, FDR = 0.007). *PIEZO2* was not a disease-wide differential gene by per-gene testing, but the proportion of vFB1.2 fibroblasts expressing it was higher in EFE and remained elevated after adjustment for age and sex (+16.1 percentage points, $P = 0.039$). The same proportion across the whole fibroblast compartment was also higher (+17.7 points, $P = 0.014$). The eight-gene mechanosensor module score (including *PIEZO2* and *KCNMA1*) was higher in vFB1.2 than in the same donor’s other fibroblasts (within-donor paired test, $P = 0.004$) and higher in EFE than in control vFB1.2 ($P = 0.001$; Table S16). *PIEZO2* and *KCNMA1* themselves increased along the pseudotime trajectory toward the activated fibroblast vFB1.2 (Figure 2E; tradeSeq, FDR $< 0.05$; Table S16).

In the mural compartment, the smooth-muscle state SMC2 acquired a myofibroblast-like, matrix-producing phenotype while retaining its contractile identity. SMC2 co-expressed the smooth-muscle contractile program (*ACTA2*, *TAGLN*, *MYH11*) with the mesenchymal marker vimentin (*VIM*) and a fibroblast program (*PDGFRA*, *POSTN*) largely absent from the other mural states and upregulated the non-canonical collagens *COL14A1* and *COL21A1* (logFC 4.6 and 10.5), whereas the fibrillar collagens *COL1A1* and *COL3A1* were unchanged relative to control smooth muscle (Figures 2A and 2B). Because SMC2 was rare in control myocardium (18 nuclei, with only 2 of 6 control donors contributing enough nuclei for pseudobulk testing), the direction of these collagen changes is robust, but their exact magnitude is uncertain.

The share was at least 3 times that of the patient's own negative control in all six patients for *COL14A1* and in five for *ABI3BP*. In two of the control hearts, *COL14A1* was detected in 19% of nuclei in both and *ABI3BP* in 9% and 8%, below every patient (28% to 37% and 15% to 22%); *ABI3BP* did not reach 3 times the negative control in either case (Figure S2; Table S8).

These are non-canonical matrix genes. A recent cross-dataset analysis of hypertrophic cardiomyopathy independently identified *COL14A1* as a major product of activated fibroblasts,[66] supporting its role in cardiac fibrosis beyond EFE, whereas *ABI3BP*, a matricellular protein, has had limited prior cardiac characterization.

Most importantly, several collagen and matrix genes (*COL14A1*, *COL21A1*, *ABI3BP*), *NRG1* in the activated fibroblast and the cardiomyocyte de-differentiation genes remained associated with the disease after adjustment for age and sex. None of them could be separated from diastolic dysfunction in this cohort. The mural and fibroblast collagen-matrix program is the clearest and strongest finding, and it remained after adjustment for age and sex. In contrast, the $NRG1^{+}$ fibroblast appears to reflect a fetal fibroblast program that remains silent in the adult pressure-loaded ventricle (below).

The compositional changes still completely separated the groups, and the main matrix and *NRG1* findings remained significant after adjusting for age and sex.

#### 3. An independent-cohort proteome confirms the matrix expansion

Of 2355 quantified proteins, 228 differed between EFE and control at a 5% false discovery rate (116 higher, 112 lower). The fibril-forming collagens and their organizers increased together, including COL1A1 (log2 fold change of +4.8), COL1A2 (+5.7), and COL3A1 (+4.9). The small leucine-rich proteoglycans OGN (+5.6), ASPN (+4.2), FMOD (+3.6), and VCAN (+5.2) also increased, with the two largest effects at DPT (+8.7, FDR 0.010) and ABI3BP (+5.9, FDR 0.010). The basement-membrane laminins moved in the opposite direction (LAMA1 −3.9, LAMB1 −2.3, LAMC1 lower). Of the 228 differentially abundant proteins, 179 were quantified from two or more unique peptides. Refitting the model on the 1650 proteins with two or more unique peptides left 15 of the 17 significant matrix proteins in Figure 3A significant, and the other two, LAMA1 and COL21A1, were quantified from a single peptide. The proteome thus reproduces, in an independent tissue and with an orthogonal method, the fibrillar-matrix expansion and basement-membrane loss of the single-nucleus fibroblast program. COL21A1 is a basement-membrane-associated collagen and, together with the basement-membrane laminins, falls outside the interstitial collagens, so the proteome separates the interstitial matrix gain from a coordinated basement-membrane loss. Because COL21A1 was quantified from a single peptide, its protein decrease is reported but not interpreted against its transcriptional increase. With the added covariate, 67 of the 116 up-proteins remained significant, and those that did not kept a median of 95% of their unadjusted log2 fold change (median adjusted FDR 0.053), consistent with reduced power in this small cohort rather than smaller effects. Thirteen of the 15 matrix proteins in Figure 3C remained significant, and IGFBP7 and POSTN fell just short (FDR 0.050). Thus, the elevation is not a passive consequence of reduced cardiomyocyte content.

The developmental weighting of the upregulated proteome indicates that the fetal program reaches the matrix and is deposited rather than remaining in a transcriptional state. The refinement concerns COL21A1, which rose in the transcriptome but fell at the protein level, along with the basement-membrane laminins. That separation suggests that the interstitial and basement-membrane compartments of the matrix are regulated in opposite directions in EFE, a distinction the transcriptome alone did not resolve. We interpret it cautiously because COL21A1 was quantified from a single peptide and the proteomic cohort comprises three patients, but its direction aligns with the basement-membrane loss seen in both modalities. Adjusting for a cardiomyocyte-content proxy leaves the matrix signal intact, so the elevation reflects matrix deposition rather than a reduced cardiomyocyte fraction in EFE tissue.

The secreted matrix proteins of the activated fibroblast and mural program are candidate circulating readouts of the fibrotic process. LTBP2, a secreted latent-TGF-β-binding protein elevated directionally in the disease fibroblast and smooth-muscle states, has independent support as a circulating fibrosis marker. Plasma LTBP2 is elevated in dilated cardiomyopathy, correlates with myocardial accumulation on biopsy, and independently predicts adverse outcomes,[67] though its diagnostic accuracy for heart failure is modest (AUC 0.67).[68] The secreted proteins COL14A1 and ABI3BP, which remained significant after adjustment for age and sex, complement it as fibrosis-proximal candidates; FBLN1 did not remain significant. Their protein-level support, however, differs. LTBP2 and ABI3BP were both significantly elevated in the independent EFE proteome, whereas COL14A1 and FBLN1 were concordant in direction but did not reach significance at that sample size. Therefore, ABI3BP and LTBP2 are the better-supported matrix candidates to carry into an assay.

#### 4. Mural-fibroblast trajectory and the endocardial-endothelial transitional state

Without an imposed starting point, the trajectory ordered nuclei along a chain linking the arteriolar pericyte (PC3), SMC2, and vFB1.2, but its root was not stable, falling in pericytes across all nuclei and in the resident fibroblast vFB1.0 among EFE nuclei. Gene-expression dynamics along this ordering (tradeSeq) reinforced its interpretation as a mesenchymal transition, as the canonical EndMT transcription factors *ZEB2* and *PRRX1*, the *NRG1–ERBB4* axis, and the fibroelastic matrix program (elastin *ELN* together with the matrix genes *ABI3BP*, *COL14A1*, and *COL21A1*) were all significantly dynamic and rose toward the mesenchymal (vFB1.2) end, whereas *ZEB1* was highest at the EC7.0 end ($FDR < 0.05$; Table S16).

Scoring the states along this axis with SCIG, which infers cell-identity genes from genomic sequence codes rather than from curated markers,[52] placed EC7.0 on the endothelial side (0.92 endothelial versus 0.25 mesenchymal across discriminating identity genes) and SMC2 and vFB1.2 on the mesenchymal side (0.94 and 0.97 mesenchymal versus 0.27 and

0.25 endothelial). Both marker-based module scoring and per-gene z-scoring returned the same ordering (Table S17). These orderings indicate a perivascular and mural contribution to the matrix-synthetic program, operating alongside a concurrent endothelial-to-mesenchymal transition. Rooted at EC7.0, the trajectory linked this disease-expanded, EndMT-marked endocardial state to the activated fibroblast vFB1.2 through SMC2 and intermediate fibroblast states. This EC7.0 state was small and almost entirely disease-derived (114 nuclei, of which only 4 came from two control donors). Its expansion is reported as complete donor-level separation, but it was too sparse in controls for differential-expression testing. Among the remaining endothelial states, none was differentially abundant, leaving the expanded, EndMT-marked EC7.0 as the principal compositional change of the endothelium in EFE.

The expanded endocardial EC7.0 state ($NPR3^+$) co-expressed mesenchymal and EndMT-associated genes (*POSTN*, *INHBA*, *BMPER*, *CDH11*). The activated vFB1.2 fibroblast expressed the EndMT driver *TGFB2*, and an unconstrained pseudotime ordering connected pericytes through smooth muscle to vFB1.2, with the canonical EndMT factors *ZEB2* and *PRRX1* rising toward the mesenchymal end (Table S16). Because pseudotemporal rooting is sensitive to the chosen starting cluster and does not establish directionality, we interpret this as suggestive of perivascular and mural contributions operating alongside an endothelial-to-mesenchymal transition, consistent with the EndMT previously described in EFE.[7,19,20] The disease-defining observation, a coordinated, collagen-producing mesenchymal expansion that includes the $NRG1^+$ activated fibroblast, with concurrent loss of oxidative cardiomyocytes, is robust to this distinction, whereas the cell of origin cannot be determined from the transcriptomic state alone.

The trajectory analysis is correlational; RNA velocity was not performed, and the drug nominations are computational.

#### 5. Cardiomyocytes de-differentiate toward an immature state

These genes were detected almost entirely within *TNNT2*/*MYH6*/*TTN*$^{+}$ cardiomyocyte nuclei (94–99% co-expression) and not in neural or Schwann cells (Table S18), ruling out contamination as the source. We therefore interpret this coordinated loss of mature identity and gain of non-canonical genes as a cardiomyocyte de-differentiation response that is not explained by age or sex.

Beyond this de-differentiation, the same cardiomyocytes showed lower expression of oxidative-phosphorylation and calcium-handling genes (Figure S5B). The oxidative-phosphorylation gene *NDUFA4* lost significance once age and sex were modeled, consistent with the younger control cohort and the postnatal metabolic maturation of cardiomyocytes; *COX7C* in stressed cardiomyocytes (vCM3) remained significant (FDR = 0.032 after adjustment). The calcium-handling genes *ATP2A2* (SERCA2) and *PLN* showed a trend toward lower expression (logFC −0.9 to −1.8) without reaching significance in any model.

The *NRG1* co-receptor *ERBB4* did not change significantly in cardiomyocytes, the inferred paracrine targets of fibroblast-derived NRG1 (vCM1/vCM2 FDR = 0.07; non-significant in every model; Figure 4E). We also resolved a stressed cardiomyocyte state marked by the fetal and stress genes *ANKRD1* and *NPPB* (vCM3; Figure 1C).

Neither myeloid nor lymphoid abundance differed significantly between EFE and control ventricles, and the $SPP1^{+}$ scar-associated macrophage states present in the atlas were not expanded in EFE. This indicates that overt immune-cell infiltration is not a prominent feature of EFE, although inflammatory signaling cannot be ruled out based on nuclear transcriptomics alone.

This program does not represent a reversion to a fetal cardiomyocyte identity. In a healthy lifespan reference, *DCLK1* and *NTRK3* are expressed at higher levels in adult cardiomyocytes than in fetal cardiomyocytes. In the adult pressure-loaded ventricle (aortic stenosis), both are lost rather than gained, so the gain reflects neither developmental reversion nor the loading. Loss of *HOPX*, by contrast, is shared with the adult loaded ventricle and likely marks a general de-maturation of the stressed cardiomyocyte. *DCLK1* and *NTRK3* instead encode stress- and survival-associated kinases. Cardiomyocyte *DCLK1* is induced in metabolic cardiomyopathy, where it drives NF-κB inflammation and hypertrophy.[69] The neurotrophin-3 receptor *NTRK3* (TrkC), implicated in cardiogenesis and in human congenital heart disease,[70] signals through pro-survival PI3K/AKT and MAPK pathways. We therefore interpret the cardiomyocyte signature as a stress-adaptive shift specific to EFE. Unlike the metabolic changes, it is robust to adjustment for age and sex, so it does not reflect the younger control cohort. Since oxidative phosphorylation is physiologically upregulated during the postnatal metabolic maturation of cardiomyocytes in the first months of life,[71,72] a developmental effect cannot be ruled out. Therefore, we interpret the metabolic and calcium-handling changes with caution, because an effect of age cannot be excluded, while the de-differentiation signature is robust to age and sex. *DCLK1* and *MAP2* encode microtubule-binding proteins. In failing adult myocardium a denser, detyrosinated microtubule network slows relaxation and early filling,[73,74] and, in mice, loss of the adhesome scaffold *SORBS2* raises microtubule detyrosination and impairs relaxation.[75] We found no transcript-level sign of this in EFE: tubulin genes, *MAP4* and *SORBS2* did not differ in vCM1/vCM2 cardiomyocytes. We therefore do not assign the gain of *DCLK1* and *MAP2* a mechanical role.

By contrast, the cardiomyocyte oxidative phosphorylation and *ERBB4* changes weakened after adjustment, so some of them may reflect the younger age of the controls and postnatal maturation rather than EFE itself.

#### 6. Cell-cell signaling and the NRG–ERBB4 axis

To test for intercellular signaling that distinguishes EFE, we inferred cell-cell communication separately in EFE and control ventricles. Control vFB1.2 nuclei were above threshold yet contributed no NRG1 signal, and cardiomyocyte *ERBB4* trended lower without reaching significance. However, *NRG1* was not a top regulator of its own program (NicheNet rank 134 of 331), and the state showed no proliferative markers, arguing against a strong self-reinforcing loop.

The analysis converged on an EGF- and FGF-centered circuit. A per-donor test also identified an upregulated *IGF1-IGF1R* axis in EFE across both the ligand and receptor sides ($P = 0.0003$), consistent with edgeR differential expression and CellChat inference. *IGF1R* signaling has been linked to endothelial-to-mesenchymal transition, although its role is context-dependent and was not functionally tested here.

We distinguished the EFE layer from the underlying muscle bundles with invading fibrosis, and classified *DCN*-positive nuclei as fibroblasts and *DCN*-negative nuclei surrounded by troponin T as cardiomyocytes (Figure S11). In one patient the *DCN* signal did not allow this classification, leaving five patients (192 650 nuclei). In the muscle bundles, *NRG1*-positive fibroblasts lay a median of 33 µm (27 to 62 µm) from the nearest *ERBB4*-positive cardiomyocyte, measured between nuclei; fibroblasts drawn at random from the same areas lay at nearly the same distance. *In situ* hybridization thus placed *NRG1* transcripts at fibroblast nuclei of the EFE layer and of the invading fibrosis, the latter tens of micrometers from *ERBB4*-positive cardiomyocytes. It did not show *NRG1* to be restricted to fibroblasts, and *NRG1* was detected at similar frequencies in two of the control hearts (Table S8). In the single-nucleus data for the same two control donors, *NRG1* was detected in 5% of fibroblast nuclei each (280 and 62 nuclei), and in the one patient with both measurements in 14% by sequencing and 27% *in situ*. *In situ* hybridization, which counts a nucleus as positive from a single signal dot, thus detected *NRG1* in a larger share of fibroblast nuclei than sequencing, and in these two hearts it did not reproduce the difference between EFE and control fibroblasts seen in the single-nucleus data (Figure 5A).

Whether NRG1/ERBB4 signaling is protective or harmful therefore cannot be assumed from expression data alone.

In our data, cardiomyocyte *ERBB4* fell in detection to 46% of nuclei from 84% in controls (×0.55, 4 of 6 EFE donors below every control, Mann–Whitney $P = 0.009$; 6 against 6 donors with at least 20 cardiomyocyte nuclei) while it rose in the fibroblasts of the same hearts, a compartment switch that mirrors the cardiomyocyte *Erbb4* loss of murine HFpEF, where restoring Erbb4 signaling is required for the benefit of empagliflozin and liraglutide.[44] We present the compensatory interpretation as a hypothesis, not a conclusion. Two limitations qualify it. First, it rests on expression rather than perturbation, and the fibroblast-derived NRG1 signal was smaller than the dominant cardiomyocyte-derived NRG2 signal. Second, the cellular source of *NRG1* remains unclear. In myocardium, it is classically endothelial- and macrophage-derived,[37] and our atlas finds it enriched in, but not exclusive to, vFB1.2, establishing *NRG1* more firmly as a marker of the activated-fibroblast niche rather than as proof of a fibroblast-autonomous source. In the muscle bundles, *NRG1*-positive fibroblasts lay within tens of micrometers of *ERBB4*-positive cardiomyocytes, close enough for *NRG1* to reach *ERBB4* by paracrine signaling,[37] so the proposed axis is anatomically plausible.

Future work should test the axis functionally in cardiomyocyte-fibroblast co-culture systems, extend the cross-disease comparison to larger cohorts, and evaluate candidate circulating markers against echocardiographic or invasive indices of diastolic function.

#### 7. The disease-defining states map onto fetal cell identities

The states that expand in EFE carry a developmental signature visible at the whole-transcriptome level, not just in individual marker genes. The activated fibroblast vFB1.2 matched the fetal matrix-producing fibroblast Fibr_4 (72% fetal neighbors, nearest window gestational weeks 20 to 27); EC7.0 matched the early-fetal endocardium Endo_9 (86% fetal, gestational weeks 13 to 19); and the depleted vCM4 matched the immature proliferative cardiomyocyte Card_9 (89% fetal, gestational weeks 20 to 27). The myofibroblast-like smooth-muscle state SMC2 was the exception, located within a fetal-and-adult mixture (34% fetal), consistent with its sparse and heterogeneous composition. Correlation-based state mapping aligned with the neighbor assignment for vFB1.2, vCM4, and placed EC7.0 at the fetal-adult boundary of the endocardial lineage (per-state assignments and matched signatures in Table S12). The disease-defining EFE states therefore resemble, at the transcriptomic level, cell states that normally belong to the developing heart rather than to the postnatal heart. The collagen and proteoglycan drivers of the up-signal (*COL1A1*, *POSTN*, *OGN*, *VCAN*) are themselves fetal-high, so the matrix expansion measured at the protein level is developmentally weighted.

*NRG1* is detected in 21% to 37% of fetal fibroblasts and in 1% to 2% of adult fibroblasts, and *PIEZO2* in 19% to 29% and in about 1%, tracking each other closely across the lifespan. In our pediatric controls, both genes were at the low, post-fetal level expected for their age. The program that normally extinguishes after birth therefore persists at fetal frequencies in the EFE fibroblast.

The load-responsive stiffness sensor *PIEZO1*, whose expression does not decline with age in healthy hearts, was essentially identical between EFE and control infant fibroblasts (9% versus 7%, +2 points, $P = 0.84$; Figure 5A, *PIEZO1* row), in contrast to *PIEZO2* and *NRG1*, which decline after fetal life in healthy hearts and were elevated in the same cells.

Because the EFE and control cohorts differed in age, we tested whether the elevated program simply reflected younger EFE donors by quantifying both genes at the vFB1.2 state level across the 14 study donors (8 EFE, 6 control) using progressive covariate adjustment. The *PIEZO2* elevation held across the model ladder, from condition alone (+14.5 points, $P = 0.084$) to condition with age (+18.0 points, $P = 0.021$) and age and sex (+16.1 points, $P = 0.039$). The same effect measured across the entire fibroblast compartment was significant at every step (+17.7 points, $P = 0.014$, with age and sex). *PIEZO2* is therefore disease-associated rather than age-driven. *NRG1* was significant in the same models for condition alone (+13.3 points, $P = 0.036$) and with age (+13.3 points, $P = 0.050$), and attenuated with sex adjustment (+11.1 points, $P = 0.086$). Along the fibroblast pseudotemporal ordering toward vFB1.2, both *PIEZO2* and *NRG1* increased as dynamic genes (tradeSeq, $FDR < 0.05$), consistent with their coordinated engagement in the activated state.

#### 8. *NRG1* marks a fetal fibroblast program gated by developmental stage

To test whether mechanical load alone is sufficient to drive the $NRG1^{+}$ fibroblast program in the absence of a fetal-like state, we examined the adult left ventricle under aortic stenosis, where a chronic pressure load is present without a developing-heart cell state. In adult aortic-stenosis fibroblasts[29] (9752 fibroblasts, 14 healthy and 5 aortic-stenosis donors), *NRG1* fell from 2.65% of fibroblasts in healthy hearts to 0.00% in aortic stenosis (Mann–Whitney $P = 0.001$), and its receptor *ERBB4* decreased from 5.15% to 0.15% ($P = 0.001$). *PIEZO2*, which declines after fetal life in healthy hearts, decreased in parallel, from

1.58% to 0.02% ($P = 0.016$). Pseudobulk differential expression yielded the same result for *NRG1* at the transcript level (log2 fold change of −6.44, FDR $3 \times 10^{-6}$; Figure 5C).

Mechanical load is therefore present and actively sensed in the aortic-stenosis fibroblast because the load-responsive sensor is induced, while the fetal *NRG1* program is not expressed.

Across the healthy human lifespan, *NRG1* in fibroblasts is a fetal feature, expressed in roughly a quarter of fetal fibroblasts and rarely found in the adult, alongside its co-expressed sensor *PIEZO2*, which follows the same fetal-to-adult decline. Despite unambiguous loading, aortic-stenosis fibroblasts did not express *NRG1* or *PIEZO2*, while the load-responsive sensor *PIEZO1* was induced. Neither could be separated from diastolic dysfunction in our cohort. Confirmation will require loading-matched cohorts spanning developmental stages. Clinically, removing the load has the predicted effect. In a two-center series that included our institution, EFE recurrence after primary resection was 20.7% in children born with aortic valve stenosis who had a Ross or Ross-Konno procedure and 62.2% in those who did not.[13] The autocrine *ERBB4* amplification was present in EFE and HFpEF fibroblasts and absent in aortic-stenosis fibroblasts.

The loading comparison relies on a single external cohort of adults with aortic stenosis, which differs from the EFE ventricle in age, chamber remodeling, disease duration, and loading, so developmental stage and adult disease context are not fully separable in that comparison; a loading-matched pediatric comparator was not available in the external single-nucleus data.

#### 9. The fibroblast program is engaged in adult heart failure with preserved ejection fraction

We next asked whether the vFB1.2 program is also expressed in the adult heart with diastolic dysfunction. *COL21A1* (×15.3), *CDH2* (×6.6) and *KCNMA1* (×7.8) were also higher in HFpEF. *POSTN*, the canonical myofibroblast marker, was not significantly different (×5.6, $P = 0.31$). In contrast to adult aortic stenosis, adult HFpEF fibroblasts expressed the *NRG1* program.

We then asked which genes of the vFB1.2 program are fetal-restricted. Combining fetal restriction with expression in HFpEF yielded four groups of genes. Nineteen genes were fetal-restricted and upregulated in HFpEF, including *ERBB4*, *NRG1*, *CDH2*, *EFNA5*, *COL21A1*, *CTNNA3*, and *ATRNL1*. Fifteen genes were fetal-restricted but not significantly upregulated in HFpEF, including *TRPM3*, *ID2*, *ID4*, *FBN2*, *FOS*, *KCNQ5*, *RCAN2*, and *EPHB2*; *TRPM3* (×0.65) and *ID2* (×0.51) were lower in HFpEF than in control in all 8 pools ($P = 0.008$), whereas *PIEZO2* was higher in HFpEF in 7 of 8 pools (×1.97) and fell short of significance in the paired test ($P = 0.15$). The largest group, 40 genes, was upregulated in HFpEF and not fetal-restricted, including *METTL24*, *CPXM2*, *KCNMA1*, and *COL14A1*, and 30 genes were neither (Figure 6C). *POSTN*, the most fetal-restricted gene in the panel (86% of fetal and 1% of adult fibroblasts), was lower in vFB1.2 than in the other fibroblast states, and *ELN* was not fetal-restricted (71% of fetal and 73% of adult fibroblasts). Among the elastogenic genes, *FBN2* was the only fetal-restricted gene retained in vFB1.2. The fetal component of the vFB1.2 program is therefore limited to a defined subset of its genes.

### 10. Reverse-signature drug repurposing

Two ERBB-family inhibitors were recovered, the EGFR-selective tyrphostin AG 1478 for SMC2 and the pan-ERBB inhibitor canertinib for EC7.0, and canertinib also reversed a cardiomyocyte signature.

Several reversers of the EFE signatures are already approved or in trials, providing clinically available exemplars of the HDAC, SRC, MEK, and HSP90 classes (Figure S9C): the HDAC inhibitor vorinostat; the SRC inhibitor dasatinib; the MEK inhibitors selumetinib, trametinib, and mirdametinib; the Phase-II agents luminespib and CI-1040; and the SRC inhibitor saracatinib, which reached Phase 1b/2a trials in idiopathic pulmonary fibrosis. The approved antifibrotic nintedanib, an FGFR and multikinase inhibitor, is another candidate based on the inferred *FGF1* and *HSPG2* inputs to *FGFR1* on the activated fibroblast (Figures 4B and 4D). Because these agents are approved for oncology, pulmonary fibrosis, and neurofibromatosis, we present them as hypothesis-generating mechanism-class candidates for experimental testing, not as ready-to-use EFE therapies.

Reverse-signature analysis of the mesenchymal program converged on antifibrotic mechanism classes rather than on any single compound (HDAC inhibition from all three states, HSP90 mainly from EC7.0 and SMC2, MEK from EC7.0, and SRC from vFB1.2), and clinically available agents from each class reverse the EFE signatures (Figure S9C). Cardiac antifibrotic data independently support the classes. HDAC inhibitors block myofibroblast transition and reduce matrix deposition in cardiac fibroblasts,[76–78] and SRC inhibition, with TGF-β suppression, represses profibrotic programs. It alleviates contractile dysfunction in fibrotic engineered heart tissue and in a mouse heart-failure model,[79] whereas HSP90 inhibition has comparatively limited cardiac-specific evidence and is less well validated. Nintedanib, an approved FGFR and multikinase inhibitor, is another candidate. It has direct preclinical evidence of cardiac antifibrotic activity, preventing TAC-induced dysfunction and fibrosis in mice,[80] and is supported here by the inferred *FGF1–FGFR1* input to the activated fibroblast. The screen also recovered two ERBB-family inhibitors, tyrphostin AG 1478 and canertinib, and canertinib reversed a cardiomyocyte signature as well. These analyses are hypothesis-generating and nominate antifibrotic, cardiomyocyte-sparing, and NRG1-sparing strategies for experimental evaluation rather than for immediate clinical use. Because the L1000 reference signatures derive from cancer cell lines, this ranking can justify mechanism classes such as SRC, HDAC, and FGFR inhibition but cannot select a specific therapy for the infant myocardium; that step will require replacing the computational nomination with EFE-specific efficacy and toxicity data from disease-relevant cells and models.

Any single-cell treatment experiment arising from these nominations should be analyzed using paired, donor- or animal-level pseudobulk models, because nuclei from one sample are not independent treatment replicates. It should also include a per-donor and per-channel doublet audit to guard against compositional artifacts.

By defining this matrix program and by placing the activated fibroblast on an endocardial-endothelial transition continuum, we reframe a lesion currently treatable only by repeated surgical resection as a defined, potentially druggable mesenchymal target. The collagen program is the feature most closely linked to the matrix stiffness driving this diastolic dysfunction and is therefore a rational therapeutic target, whereas the *NRG1* response may be compensatory.

#### 11. A published EFE multiome reprocessed with our states

In the single-nucleus multiome of Yu et al.[21] (three EFE and three control hearts), reprocessed in four ways with the states defined as in our atlas, the three states of the axis were present in every EFE heart, and SMC2 made up 9% to 64% of the mural nuclei of the EFE hearts against 0% to 3% of those of the controls in every processing (Figure S10A; Table S15). vFB1.2 separated the groups in three of the four processings and EC7.0 in the three processings with the atlas pipeline. With three hearts per group, these comparisons are descriptive. Within the EFE hearts, nuclei in the vFB1.2 state were more accessible than the other fibroblasts of the same heart at *NRG1* and *KCNMA1*, and more weakly at *ELN* and *PIEZO2*, when reads were counted in the ENCODE registry of regulatory elements, in agreement with the RNA of the same nuclei; only at *KCNMA1* did the result hold however elements were defined (Figure S10B; Table S15). SMC2 nuclei were likewise more accessible than the other mural nuclei at *ELN*.

Our ordering from EC7.0 through smooth muscle to activated fibroblast describes a convergent, though not necessarily equivalent, view of linked endothelial and mesenchymal remodeling. Scored with SCIG, a sequence-code identity classifier developed by the same group,[52] the transitional state closest to the endocardium retains endothelial identity, while downstream states have acquired mesenchymal identity; thus, the two studies resolve different points on one transition rather than different cell populations. Against this shared backbone, the present donor-level cohort further defines the non-canonical collagen program (*COL14A1*, *COL21A1*, *ABI3BP*), which remains after adjustment for age and sex; situates it within NRG1–ERBB4 signaling; and nominates NRG1-sparing therapies. The convergence of orthogonal modalities across cohorts from the same institution within the same EndMT-derived population strengthens these findings rather than supersedes them.

### Supplemental Figures

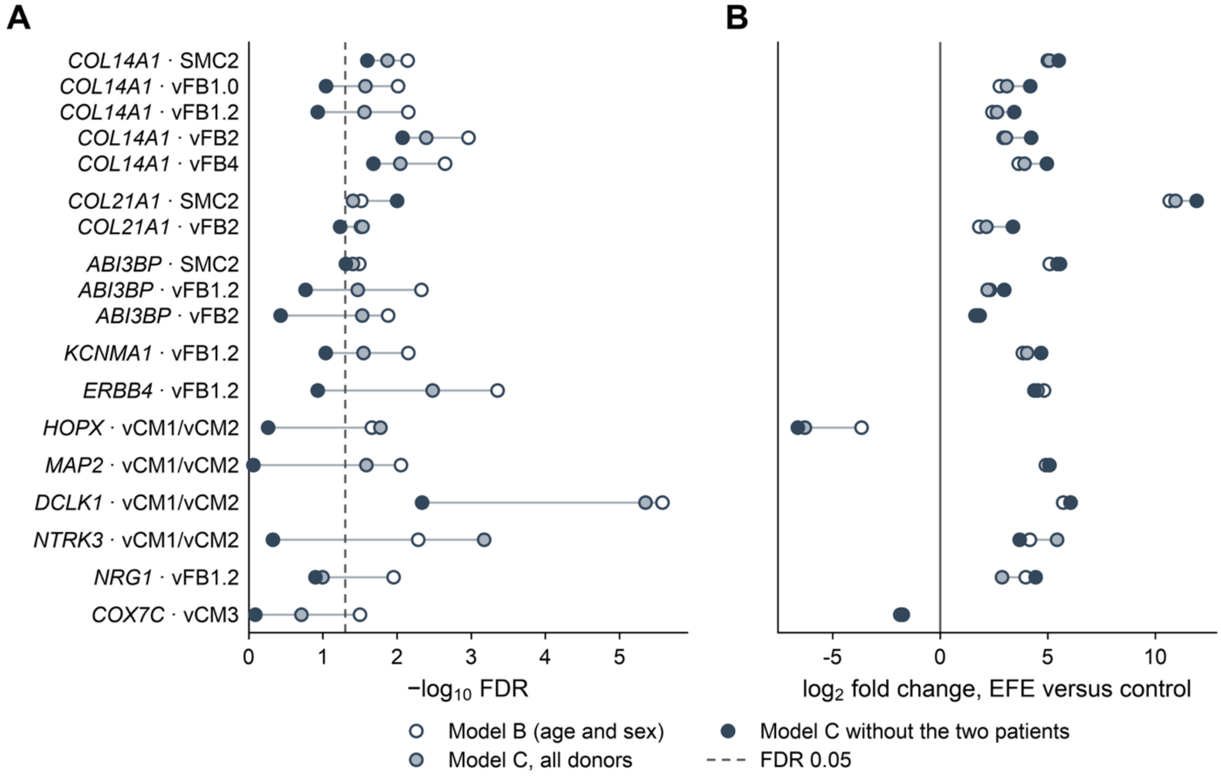


**Figure S1. Model C as a sensitivity analysis.** Genes named in the text, each in the cell state in which it is reported, under Model B (adjusted for age and sex; open circles), under Model C (Model B plus diastolic dysfunction; all donors; gray) and under Model C fitted without the two patients who were classified from a pressure measured after the resection (filled). (**A**) FDR; dashed line, FDR 0.05. (**B**) $\log_2$ fold change, EFE versus control. All 18 are significant under Model B, 16 under Model C, and 6 under Model C without the two patients; without the two patients the fold change is larger than under Model B in 15 of the 18 (median ratio 1.12). When diastolic dysfunction was added to Model B (Model C), 608 of the 3471 gene and cell-state pairs that were significant in Model A remained significant (17.5%). Without the two patients who were classified from a pressure measured after the resection, 110 of 3462 remained (3.2%), with unchanged fold changes in the pairs that dropped out (median ratio 1.05). Only one patient with EFE is then without diastolic dysfunction, so the loss reflects power, and we did not interpret it. Full results are in Tables S6 and S7.

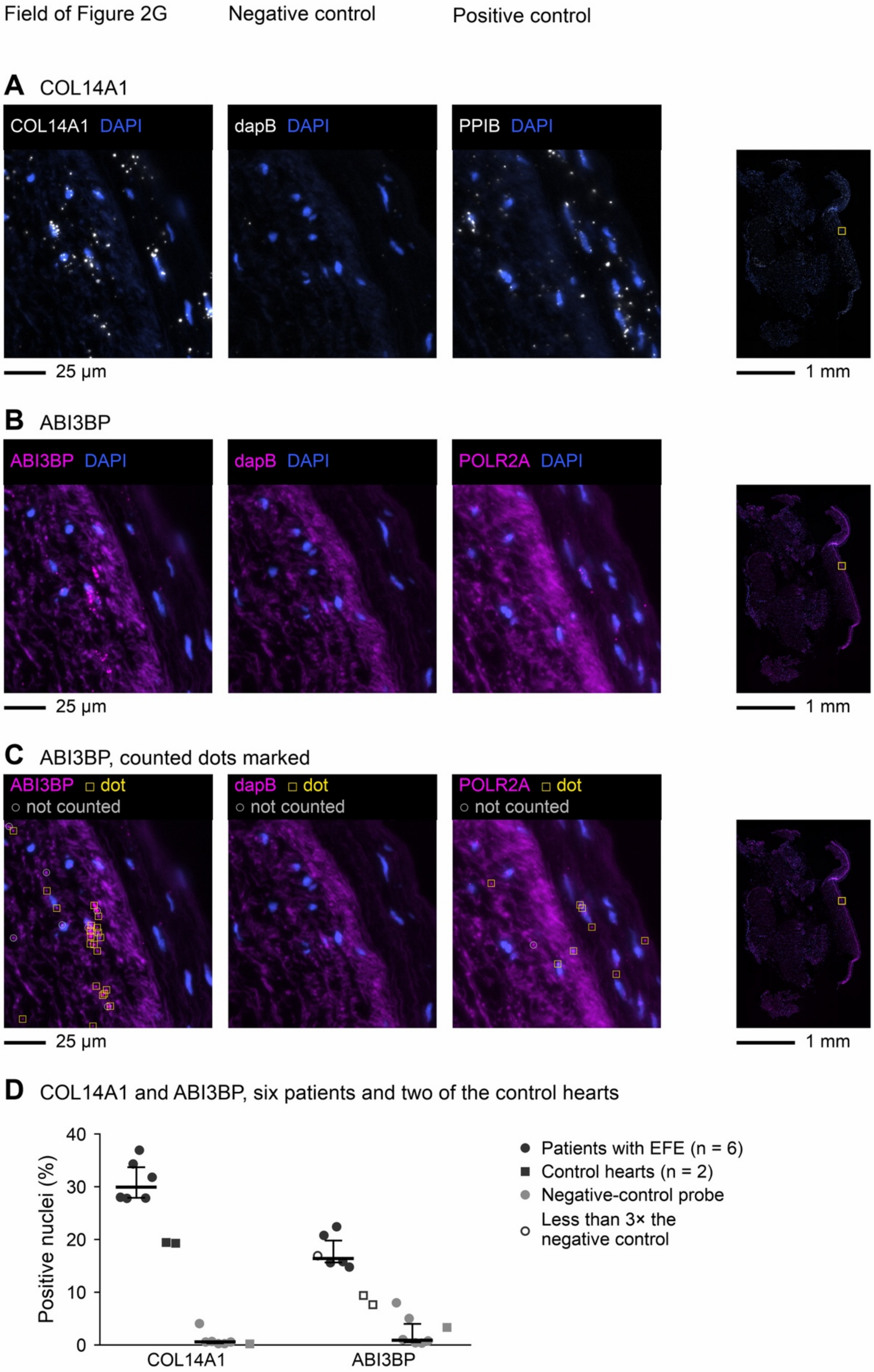

Field of Figure 2G
Negative control
Positive control
A COL14A1
COL14A1 DAPI
dapB DAPI
PPIB DAPI
25 µm
1 mm
B ABI3BP
ABI3BP DAPI
dapB DAPI
POLR2A DAPI
25 µm
1 mm
C ABI3BP, counted dots marked
ABI3BP □ dot
○ not counted
dapB □ dot
○ not counted
POLR2A □ dot
○ not counted
25 µm
1 mm
D COL14A1 and ABI3BP, six patients and two of the control hearts
Positive nuclei (%)
40
30
20
10
0
COL14A1
ABI3BP
● Patients with EFE (n = 6)
■ Control hearts (n = 2)
● Negative-control probe
○ Less than 3× the negative control

**Figure S2. The field of Figure 2G beside its controls, and *COL14A1* and *ABI3BP* in two of the control hearts.** Left column: the field of the EFE layer of patient 5 shown in Figure 2G. Second and third columns: the corresponding place of the sections of the same tissue block that carried the negative-control probe (*dapB*) and the positive-control probes (*PPIB* in the channel of *COL14A1*, *POLR2A* in the channel of *ABI3BP*), shown with the same display range as the field. (**A**) *COL14A1* (white). (**B**) *ABI3BP* (magenta). (**C**) *ABI3BP*, with a square around every dot that was counted and a circle around every bright object that was not counted. DAPI, blue. Right column: the whole section, with the field framed in yellow. Each picture of the first three columns is 125 µm wide; scale bars, 25 µm and, in the right column, 1 mm. (D) Share of all nuclei of the second section with at least one dot of *COL14A1* and of *ABI3BP* in the six patients of Figure 2H (circles) and in two of the control hearts (squares), each beside the negative-control probe (gray). Control heart 2 had no control slide of its own and is shown against the negative control of control heart 1. Open symbols: less than 3 times the negative control. Bars: median and quartiles of the patients.

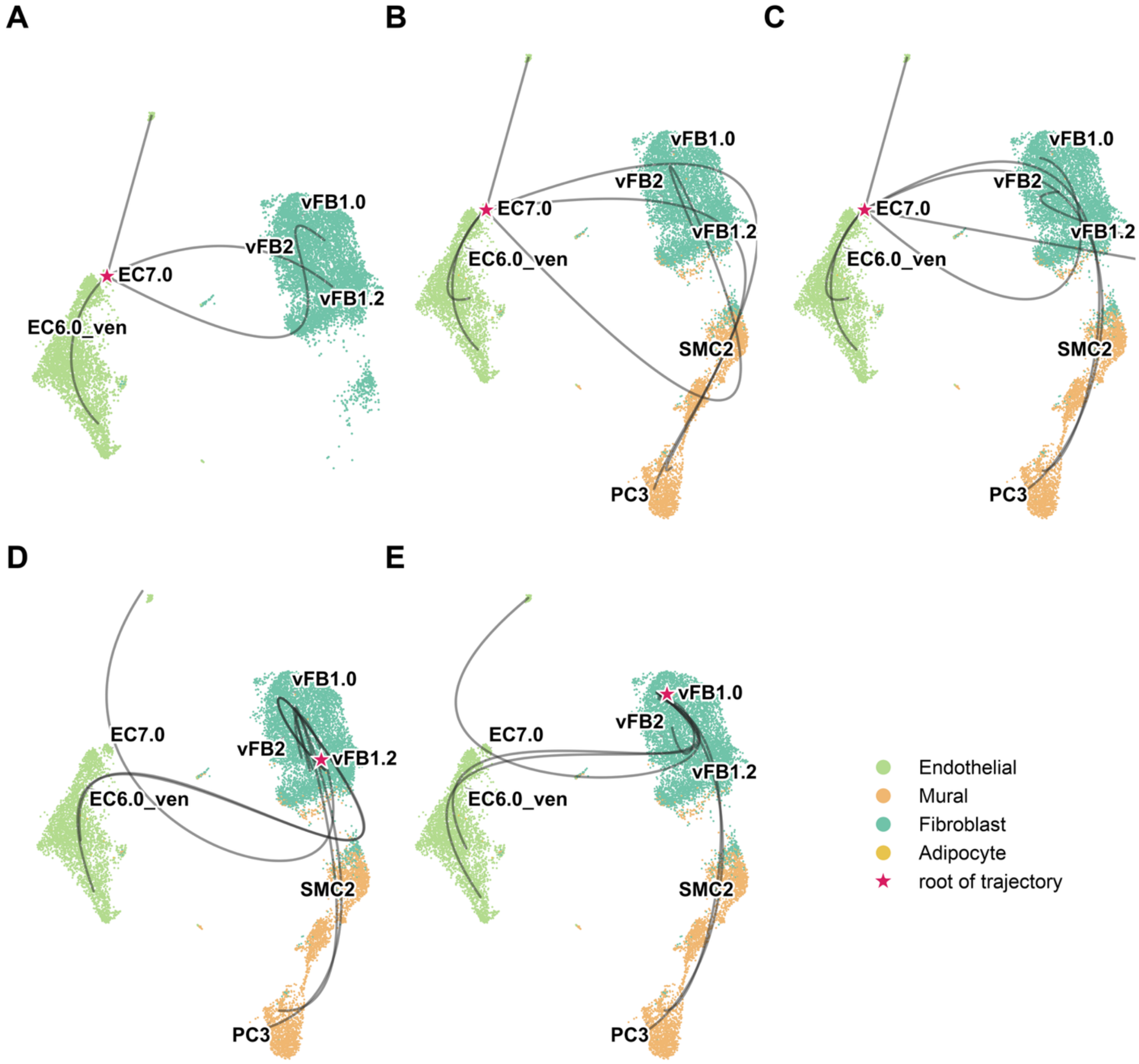


**Figure S3. Trajectory rooting sensitivity.** Slingshot pseudotemporal orderings of the EFE mural, fibroblast, and endothelial nuclei under five rooting hypotheses, using the same lineage-colored layout as Figure 2E (cells colored by lineage; trajectory backbones drawn through state centroids; the root of each trajectory is starred): (**A**) EC7.0 as the start, endothelial and fibroblast nuclei; (**B**) EC7.0 as the start, all nuclei; (**C**) EC7.0 as the start, no end imposed; (**D**) vFB1.2 as the end, no start imposed; (**E**) unconstrained. Imposing EC7.0 as the start (**A–C**) yields an endothelial-to-mesenchymal ordering, whereas the end-only and unconstrained specifications (**D**, **E**) root the trajectory in the fibroblast states vFB1.2 and vFB1.0, respectively. Therefore, the inferred origin depends on the chosen root, and the orderings do not establish directionality.

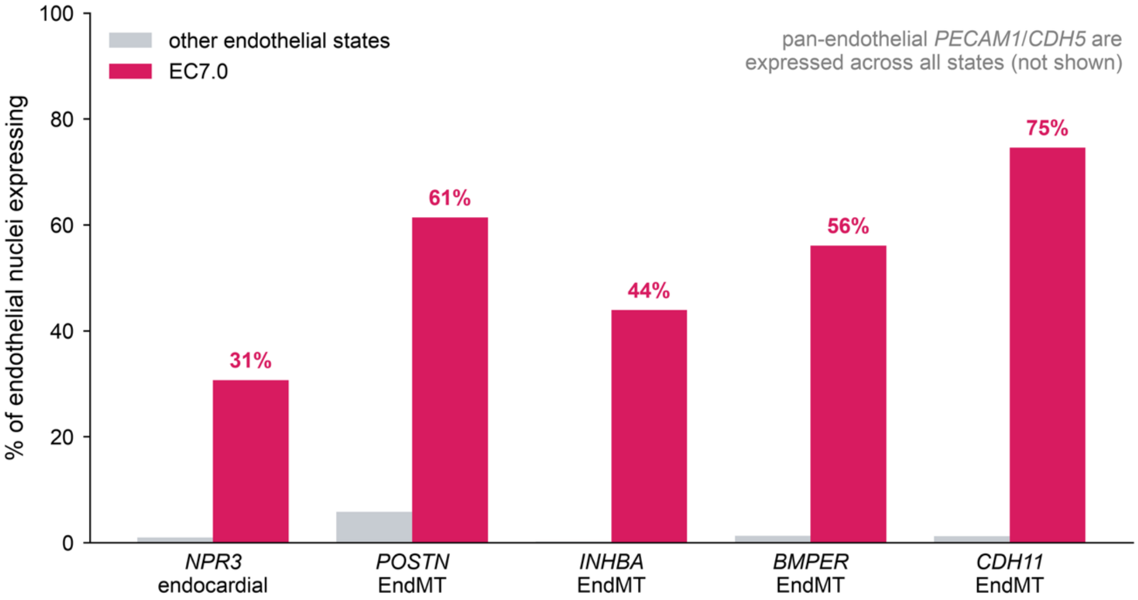


**Figure S4. EC7.0 is an endocardial, EndMT-marked state within the endothelial compartment.** Percentage of endothelial-lineage nuclei expressing the endocardial marker *NPR3* and the EndMT-associated genes *POSTN*, *INHBA*, *BMPER,* and *CDH11* in EC7.0 versus all other endothelial states (computed within the endothelial subset, whereas Table S2 compares each state with all other nuclei of the atlas; Seurat FindMarkers, all adjusted $P < 1 \times 10^{-80}$). EC7.0 is distinguished by *NPR3* (31% versus ~1% elsewhere) and the EndMT markers *CDH11* (75% versus 1%), *INHBA* (44% versus 0.2%), *BMPER* (56% versus 1%), and *POSTN* (61% versus 6%), whereas pan-endothelial *PECAM1*/*CDH5* is expressed across all endothelial states.

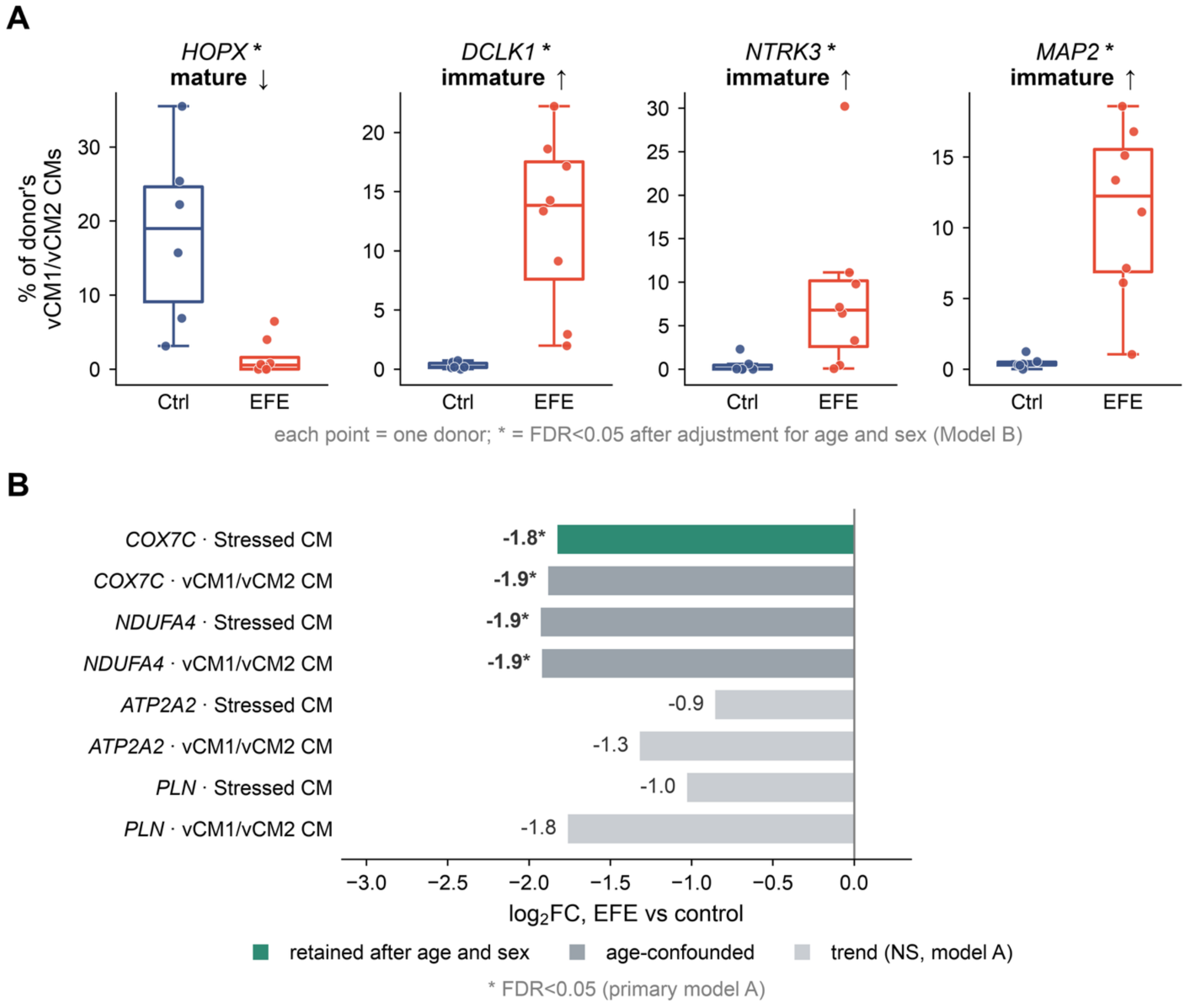


**Figure S5. Cardiomyocyte de-differentiation in EFE is robust to adjustment for age and sex, against a background of partly age-confounded metabolic decline.** (**A**) Cardiomyocyte de-differentiation. Per-donor fraction of vCM1/vCM2 cardiomyocyte nuclei expressing each gene, control versus EFE (each point is one donor; box, median, and interquartile range). The mature-cardiomyocyte marker *HOPX* is lost (16.6% of control versus 2.3% of EFE nuclei) while the non-canonical genes *DCLK1*, *NTRK3*, and *MAP2* are gained; all four are significant after adjustment for age and sex (asterisk, FDR < 0.05, Model B). The signature arises within *TNNT2*/*MYH6*/$TTN^{+}$ cardiomyocyte nuclei rather than from neural contamination (Table S18). (**B**) Lower expression of oxidative-phosphorylation and calcium-handling genes is partly confounded by age. Patient-level pseudobulk $\log_2$ fold change (EFE versus control) for oxidative-phosphorylation (*COX7C*, *NDUFA4*) and calcium-handling (*ATP2A2*, *PLN*) genes in stressed (vCM3) and vCM1/vCM2 cardiomyocytes; bar color encodes nested-model behavior: retained after adjustment for age and sex, age-confounded (lost at age and sex), or a non-significant trend. In stressed cardiomyocytes, *COX7C* is the only oxidative gene that persists after adjustment for age and sex (asterisk, FDR $< 0.05$ in the primary model).

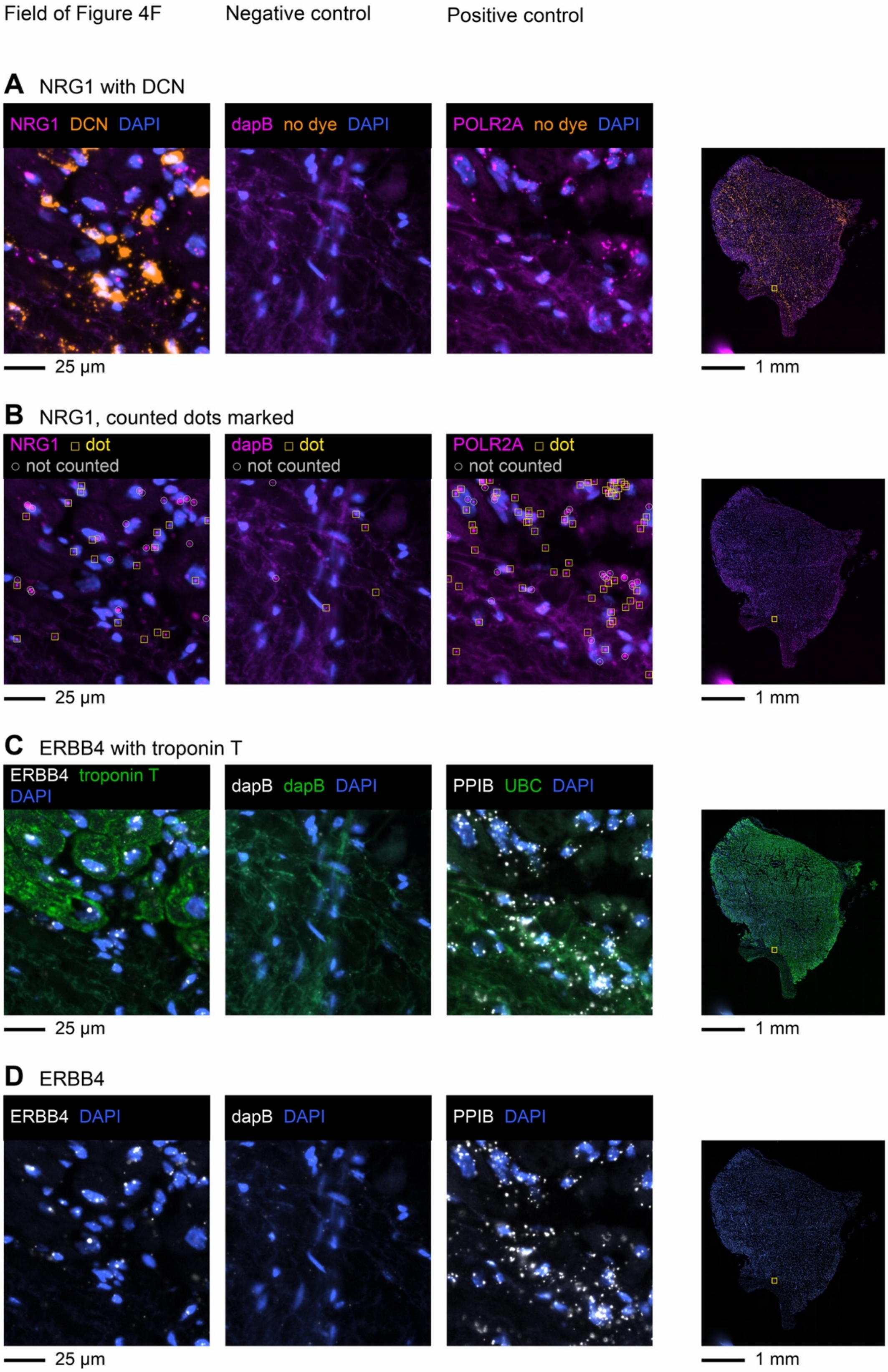

Field of Figure 4F
Negative control
Positive control
A NRG1 with DCN
NRG1 DCN DAPI
dapB no dye DAPI
POLR2A no dye DAPI
25 µm
1 mm
B NRG1, counted dots marked
NRG1 □ dot ○ not counted
dapB □ dot ○ not counted
POLR2A □ dot ○ not counted
25 µm
1 mm
C ERBB4 with troponin T
ERBB4 troponin T DAPI
dapB dapB DAPI
PPIB UBC DAPI
25 µm
1 mm
D ERBB4
ERBB4 DAPI
dapB DAPI
PPIB DAPI
25 µm
1 mm

**Figure S6. The field of Figure 4F beside its controls.** Left column: the field of patient 3 shown in Figure 4F (the EFE layer at its border to the muscle). Second and third columns: the corresponding place of the sections of the same tissue block that carried the negative-control probe (*dapB*) and the positive-control probes (*POLR2A* in the channel of *NRG1*, *PPIB* in the channel of *ERBB4*, *UBC* in the channel of the troponin T antibody), shown with the same display range as the field. (**A**) *NRG1* (magenta) with *DCN* (orange), as in Figure 4F. (**B**) *NRG1*, with a square around every dot that was counted and a circle around every bright object that was not counted. (**C**) *ERBB4* (white) with the troponin T antibody (green), as in Figure 4F. (**D**) *ERBB4*. DAPI, blue. Right column: the whole section, with the field framed in yellow. Each picture of the first three columns is 125 µm wide; scale bars, 25 µm and, in the right column, 1 mm.

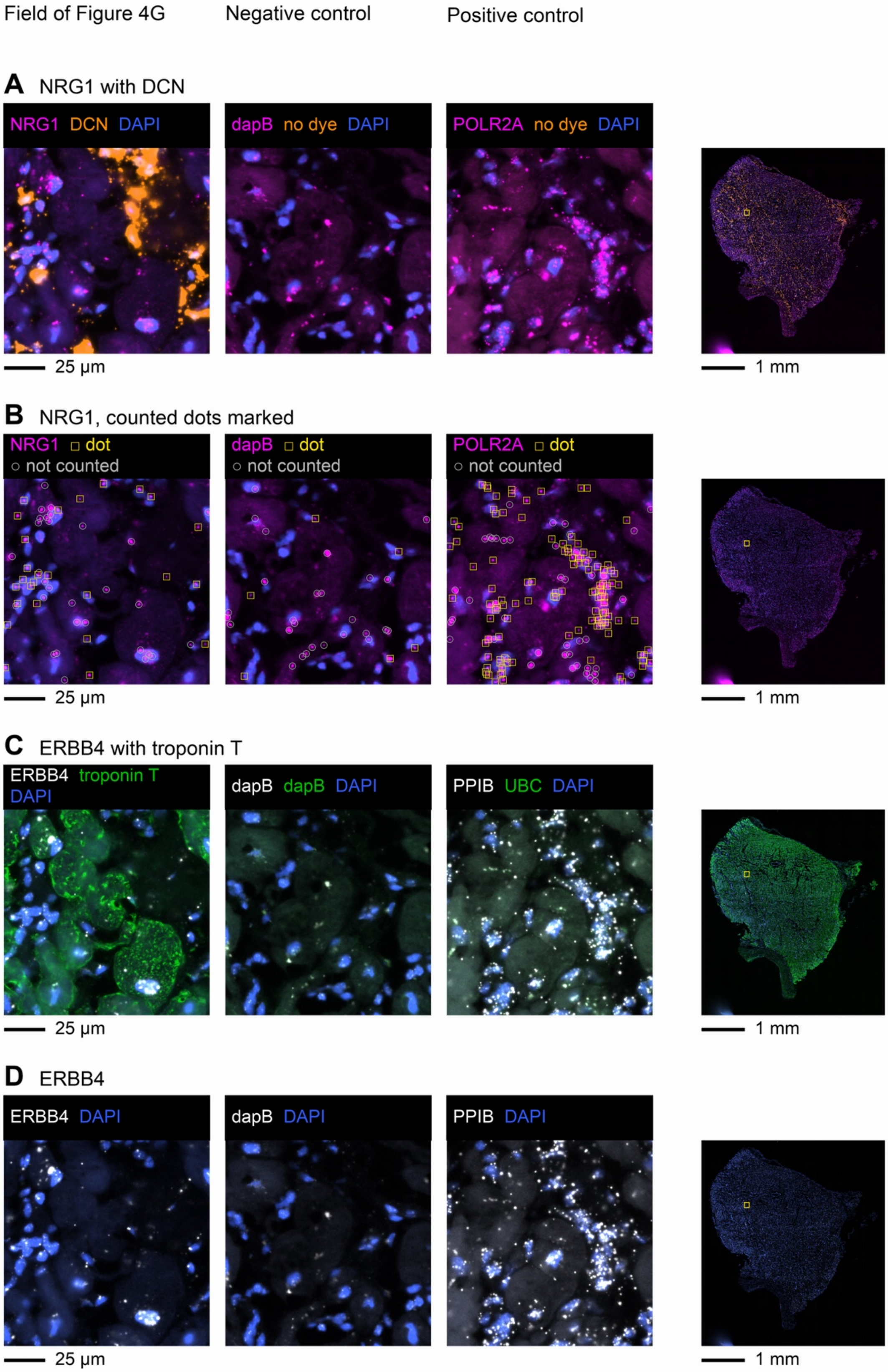

Field of Figure 4G
Negative control
Positive control
A NRG1 with DCN
NRG1 DCN DAPI
dapB no dye DAPI
POLR2A no dye DAPI
25 µm
1 mm
B NRG1, counted dots marked
NRG1 □ dot ○ not counted
dapB □ dot ○ not counted
POLR2A □ dot ○ not counted
25 µm
1 mm
C ERBB4 with troponin T
ERBB4 troponin T DAPI
dapB dapB DAPI
PPIB UBC DAPI
25 µm
1 mm
D ERBB4
ERBB4 DAPI
dapB DAPI
PPIB DAPI
25 µm
1 mm

**Figure S7. The field of Figure 4G beside its controls.** Left column: the field of patient 3 shown in Figure 4G (muscle bundles with invading fibrosis). Second and third columns: the corresponding place of the sections of the same tissue block that carried the negative-control probe (*dapB*) and the positive-control probes (*POLR2A* in the channel of *NRG1*, *PPIB* in the channel of *ERBB4*, *UBC* in the channel of the troponin T antibody), shown with the same display range as the field. (**A**) *NRG1* (magenta) with *DCN* (orange), as in Figure 4G. (**B**) *NRG1*, with a square around every dot that was counted and a circle around every bright object that was not counted. (**C**) *ERBB4* (white) with the troponin T antibody (green), as in Figure 4G. (**D**) *ERBB4*. DAPI, blue. Right column: the whole section, with the field framed in yellow. Each picture of the first three columns is 125 µm wide; scale bars, 25 µm and, in the right column, 1 mm.

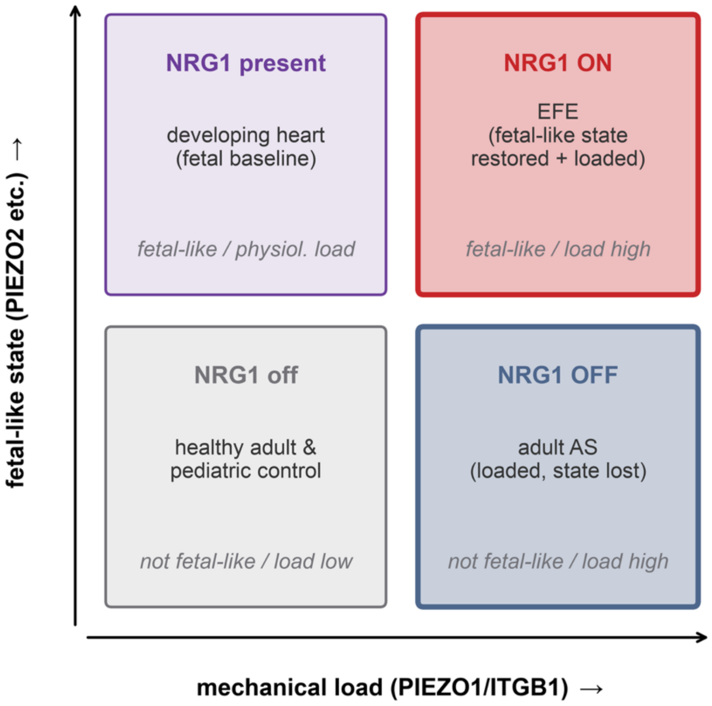


**Figure S8. State-by-load logic.** In the developing heart and in EFE, the fetal-like fibroblast state is present, and under loading, *NRG1* is expressed; in the loaded adult ventricle (aortic stenosis), the fetal-like state is absent, and *NRG1* is off; in unloaded and healthy states, *NRG1* is off.

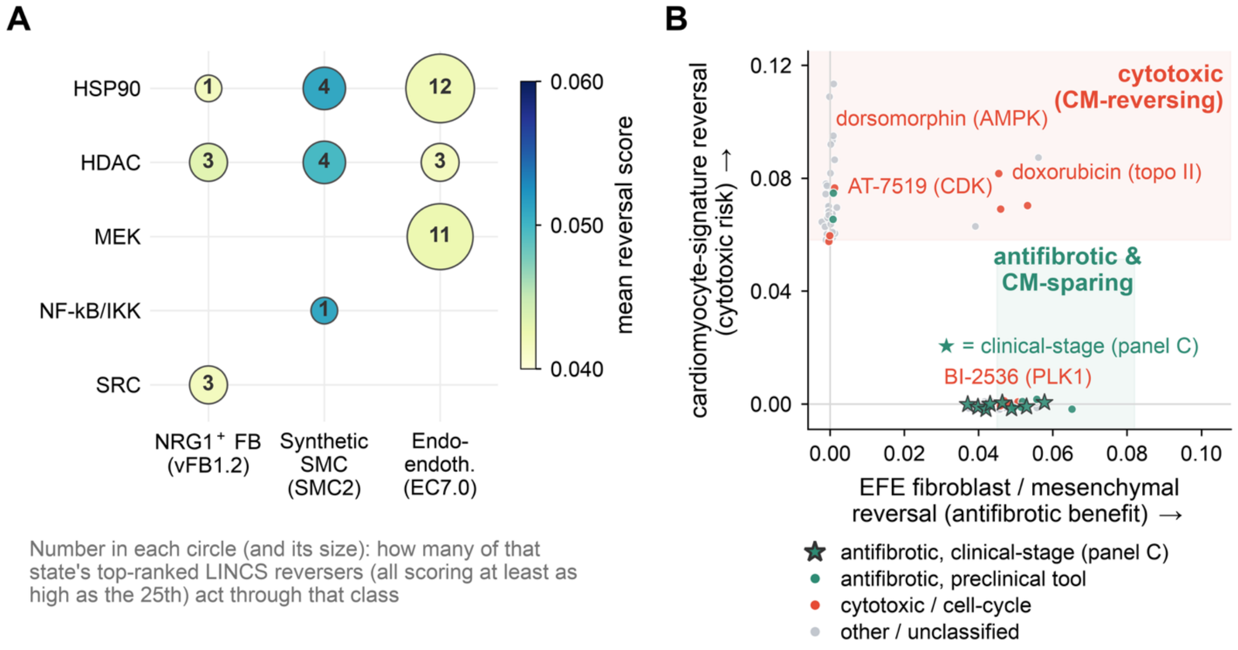


**C**

| Compound | Mechanism | Clinical status |
| --- | --- | --- |
| ★ vorinostat | HDAC | **Approved — cutaneous T-cell lymphoma** |
| ★ dasatinib | SRC / ABL | **Approved — chronic myeloid leukemia** |
| ★ selumetinib | MEK1/2 | **Approved — NF1 plexiform neurofibroma** |
| ★ trametinib | MEK1/2 | **Approved — melanoma (BRAF V600)** |
| ★ mirdametinib (PD-0325901) | MEK1/2 | **Approved 2025 — NF1 plexiform neurofibroma** |
| ★ luminespib (NVP-AUY922) | HSP90 | Phase II (oncology); discontinued |
| ★ CI-1040 (PD-184352) | MEK1/2 | Phase II, first-in-class MEK; discontinued |
| ★ saracatinib | SRC | Phase 1b/2a — IPF (orphan drug) |

Mechanism classes correspond to panel A; ★ green = approved, amber = in clinical trials. Five further reversers (radicicol, geldanamycin, trichostatin A, scriptaid, withaferin-a) act through the same classes but are preclinical tools.

**Figure S9. Reverse-signature drug repurposing identifies antifibrotic, cardiomyocyte-sparing mechanism classes.** (**A**) Antifibrotic mechanism classes among the LINCS L1000 (L1000CDS2) perturbations that reverse the EFE mesenchymal signatures, resolved by state: each circle represents a mechanism class enriched among a state’s top-ranked reversers (all scoring at least as high as the 25th), sized by the number of reversers in that class and colored by the mean reversal score. HDAC inhibition is contributed by all three states; HSP90 inhibition mainly by EC7.0 and SMC2; MEK inhibition by EC7.0; and SRC inhibition by vFB1.2. (**B**) Target tractability. Each perturbation is plotted by its reversal of the fibroblast and mesenchymal signatures (x, antifibrotic benefit) against its reversal of the cardiomyocyte signatures (y, cytotoxic risk). Antifibrotic-class compounds (green) reverse the mesenchymal program with cardiomyocyte scores near zero (cardiomyocyte-sparing). Stars mark those that are approved or in clinical trials; the cardiomyocyte signatures are reversed mainly by unclassified compounds (gray), including the AMPK inhibitor dorsomorphin, and by cytotoxic and cell-cycle agents (red; doxorubicin and the CDK inhibitor AT-7519). (**C**) The antifibrotic reversers of the EFE signatures that are clinically available, with mechanism class and status: five approved agents (vorinostat, dasatinib, selumetinib, trametinib, and mirdametinib); two that reached Phase II (luminespib, CI-1040); and the SRC inhibitor saracatinib, which reached Phase 1b/2a. Five additional reversers act through the same classes but are preclinical tools. Scores are modest cosine overlaps, interpreted at the convergent mechanism level; full rankings are in Table S14. Hypothesis-generating.

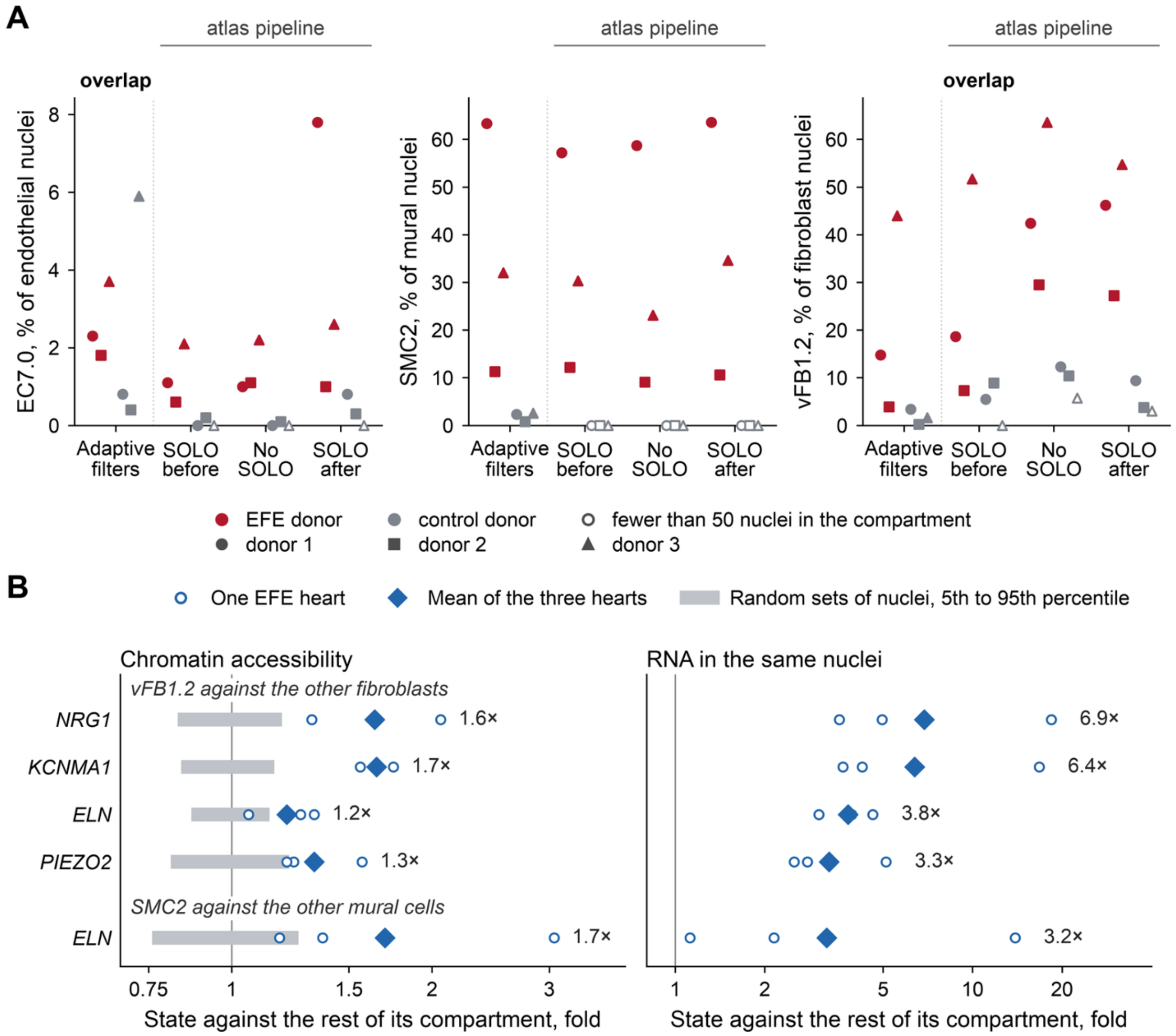


**Figure S10. Composition and chromatin of the transitional states in the published EFE multiome.** Single-nucleus multiome data from Yu et al.[21] (three EFE and three control left ventricles; GSE311511), reprocessed with the cell states of our atlas. (**A**) Share of EC7.0, SMC2, and vFB1.2 within their compartment for each heart, in four processings of the RNA data, one with adaptive filters and Scrublet doublet scores and three with the atlas pipeline, in which SOLO doublet scores were trained on all barcodes before its thresholds, not applied, or trained after them. Open symbols, fewer than 50 nuclei in the compartment; 'overlap', at least one EFE heart not above every control. (**B**) Within the three

EFE hearts, chromatin accessibility (left) and RNA (right) of vFB1.2 and SMC2 nuclei against the rest of their compartment at five state and gene pairs, with chromatin reads counted in the ENCODE registry of candidate cis-regulatory elements (version 4), the analysis fixed beforehand. Open circles, single hearts; diamonds, mean of the three hearts; gray bars, 5th to 95th percentiles of 1000 random sets of nuclei of the same size from the same compartment and heart. All five pass at $q \leq 0.10$ (Benjamini–Hochberg over 36 tests); only vFB1.2 at *KCNMA1* also passes in the four other analyses, which are in Table S15. The RNA is not independent evidence, because the states were named from the RNA of these nuclei. With three hearts per group, these data are descriptive.

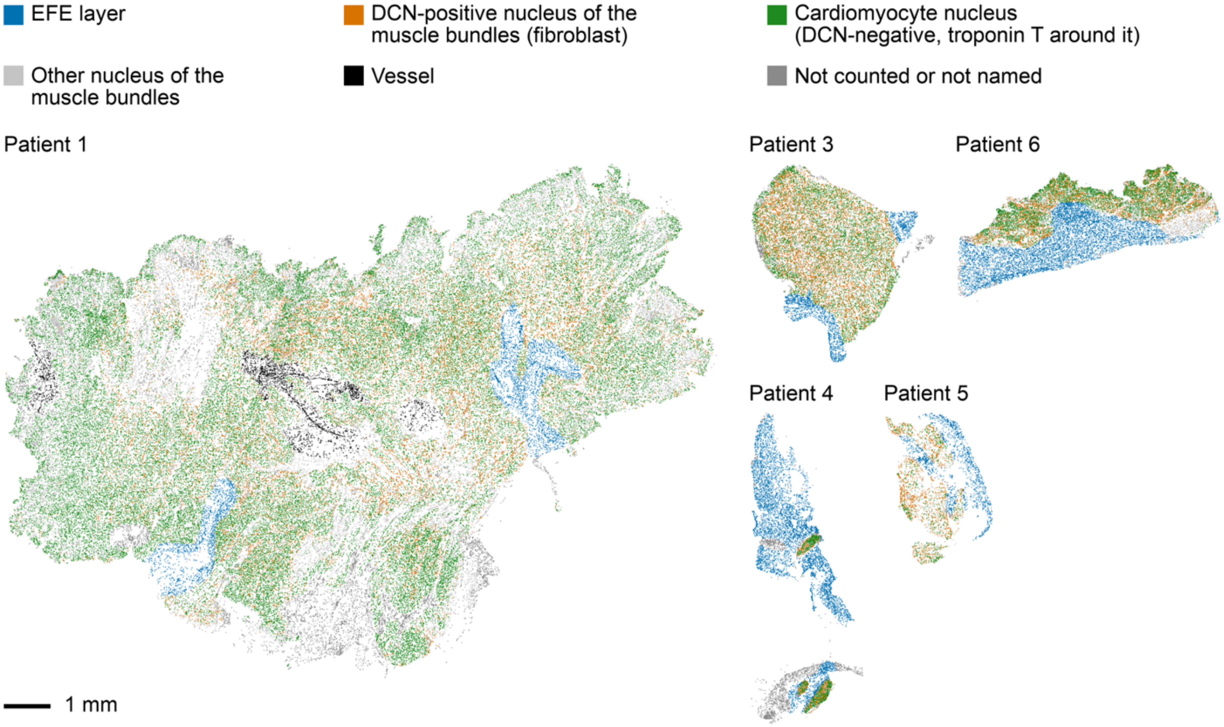


**Figure S11. Tissue and cell class in the sections of five patients.** Every nucleus of the sections of patients 1, 3, 4, 5, and 6, drawn by tissue and cell class. The EFE layer was outlined by D.D.-G.; the remaining named tissue is muscle bundles with invading fibrosis. In the muscle bundles a *DCN*-positive nucleus was classified as a fibroblast and a *DCN*-negative nucleus with troponin T around it as a cardiomyocyte. *DCN*-positive nuclei made up 16 to 50% of the nuclei of the muscle bundles and 4 to 59% of those of the EFE layer. Patient 2 is not shown because its *DCN* signal did not allow cell classes (Table S8). All sections are drawn at one scale; scale bar, 1 mm.

### Supplemental Tables

Tables S1 to S20 are provided as separate Excel files.

65. Gaal J, Diaz-Gil D, von Mueffling A, et al. Fibroelastic remodelling of the endocardium on the right side of the heart: Endothelial-to-mesenchymal transition in pulmonary atresia

with intact ventricular septum. *Eur J Cardiothorac Surg*. 2026;68(4):ezag143. doi:10.1093/ejcts/ezag143.
